# Exometabolomics-transcriptomics reveals plant transporter-exudate associations

**DOI:** 10.64898/2026.12.16.774508

**Authors:** Fangfei Niu, Christos Theodorou, Shiwen Yang, Christoph Crocoll, Jia Min Lee, Marek Mutwil, Deyang Xu

**Affiliations:** Department of Plant and Environmental Sciences, Faculty of Science, University of Copenhagen, Frederiksberg, Denmark

## Abstract

Plants actively reshape the chemistry of the rhizosphere and phyllosphere through the release of specialized and primary metabolites, yet how stress-induced intracellular metabolic reprogramming is coupled to selective exudation remains poorly understood. Here we establish an integrated exometabolomics-transcriptomics framework to identify candidate exporters underlying stress-responsive exudation in Arabidopsis thaliana. Using hydroponically grown seedlings exposed to immune elicitors and nutrient deprivation, we profiled metabolites in paired seedling tissues and exudates and found that each perturbation generated a distinct chemical signature, with exudates exhibiting stronger treatment specificity than internal metabolite pools. To connect exudate responses to transporter function, we integrated metabolite variation with transporter gene expression using structural equation modelling and co-expression analysis, assigning candidate exporters to metabolites across four treatments. Transcript modules associated with exudate metabolites were enriched for transporter genes, whereas those associated with seedling metabolites mainly reflected broader metabolic reprogramming. Predicted transporter-metabolite pairs recapitulated previous experimental evidence, and were validated in a case study on the exudation of long-chain glucosinolates by UMAMIT29 in response to nutrient deprivation. Together, this work provides a general strategy for linking exudate chemistry to candidate exporters and a resource for dissecting the molecular basis of plant chemical communication.

## Introduction

Plants release a substantial fraction of newly assimilated resources to their immediate surroundings. Estimates suggest that up to 10-30% of photosynthetically fixed carbon and a measurable fraction of plant nitrogen can be transferred to the external milieu as rhizodeposits and surface-associated secretion, comprising diverse primary metabolites and specialized metabolites. These compounds diversify the physicochemical landscape at the plant-environment interface, creating niches on roots and aerial surfaces that shape interactions with surrounding organisms.

Throughout their life cycle, plants encounter a wide range of environmental challenges, including both biotic and abiotic stresses. Multiple studies have documented stress-associated shifts in the composition and abundance of root- and leaf-associated exudates (Tawaraya *et al*., 2014; Gargallo-Garriga *et al*., 2018; Tawaraya *et al*., 2018; Matern *et al*., 2019; Chai & Schachtman, 2022; Mashabela *et al*., 2022; Baker *et al*., 2024). Release to the plant exterior can arise from several processes, including diffusion, tissue turnover, and leakage after damage, yet growing evidence indicates that a substantial part of exudation is selective and transporter-mediated, requiring translocation across cellular and surface barriers (Baetz & Martinoia, 2014; Sasse *et al*., 2018; Vives-Peris *et al*., 2020). For example, strigolactone secretion is induced under phosphate starvation, and their exudation depends on G-type ATP-Binding Cassette (ABC) transporters (Akiyama *et al*., 2005; Kretzschmar *et al*., 2012) and related ABCG family members in other species (Ban *et al*., 2025; Shi *et al*., 2025). In Arabidopsis, the ABC transporter ABCG37/PDR9 is required for the secretion of predominantly highly oxygenated (catecholic) coumarins under iron deficiency, and this secretion promotes iron acquisition and influences rhizosphere interactions (Ziegler *et al*., 2016b; Ziegler *et al*., 2017). In addition, ABCG transporters export lipidic cutin precursors that determine surface properties, whereas Multidrug and toxic compound extrusion (MATE) transporters such as DTX18 mediate the export of hydroxycinnamic acid amides, phenylpropanoid-derived antimicrobials that accumulate at the leaf surface (Dobritzsch *et al*., 2016; Elejalde-Palmett *et al*., 2021).

Most exporters of plant exudates characterized so far belong to ABC or MATE transporter families, a relatively small subset of the entire plant transporter classes. Consequently, the roles of other transporter families in exudation remain largely unknown. One reason is that transporter-substrate relationships are often defined one metabolite at a time through targeted genetics and biochemistry. This reductionist approach leaves systems-level questions: which metabolites are preferentially secreted under different environmental challenges, and which transporters control their secretion across root (rhizosphere) and leaf (phyllosphere) interfaces? Addressing those gaps has been difficult due to three major hurdles. First, profiling chemically complex seedling exudate mixtures across multiple conditions is technically demanding, complicating comparisons between internal metabolite pools and exuded compounds. Second, there is no standard framework for integrating exudate metabolomics with matched plant transcriptomes, which hinders systematic linking of stress-responsive transporter genes to their putative exuded substrates. Third, simple correlation and regression analyses cannot separate the effect of a treatment on transporter-mediated exudation from its direct effect on internal metabolite pools when multiple variables are involved.

Here, we address these limitations with a multi-omics strategy that links stress-responsive exudates to candidate exporters. We establish an exometabolomics pipeline that profiles seedling exudates across a panel of abiotic and biotic stresses alongside metabolite profiling of corresponding seedlings, enabling discrimination between changes in internal pools and changes in exudation. In parallel, transcriptome profiling under the same stress conditions links transporter genes with coordinated stress responses. By integrating both datasets, we identify co-regulated transporter-metabolite relationships consistent with regulated exudation, providing a framework for facilitating transporter discovery and mechanistic understanding of metabolite exudation in plant stress responses.

## Results

### Metabolic profiling of seedling and seedling exudate under immune elicitors and nutrient starvations

To investigate how different stresses affect seedling metabolism and seedling exudation, we established a sterile hydroponic culture system (Figure 1a) and standardized data analysis pipeline for both seedling metabolomes and exudate metabolomes (Figure 1b). Arabidopsis seedlings were grown for 14 days in this controlled setup, then exposed to four treatments for 48 h. Samples were collected at a single time point, at the end of 48-h treatment: flagellin22 (flg22) and chitin (mimicking bacterial and fungal immune elicitors, respectively), and nitrogen or phosphate starvation (simulating nutrient deprivation). The system ensured homogeneous exposure of all seedlings to each treatment and reliable collection of exudates across different treatments, allowing direct comparison of metabolic responses in seedlings versus exudates.

**Figure 1.**
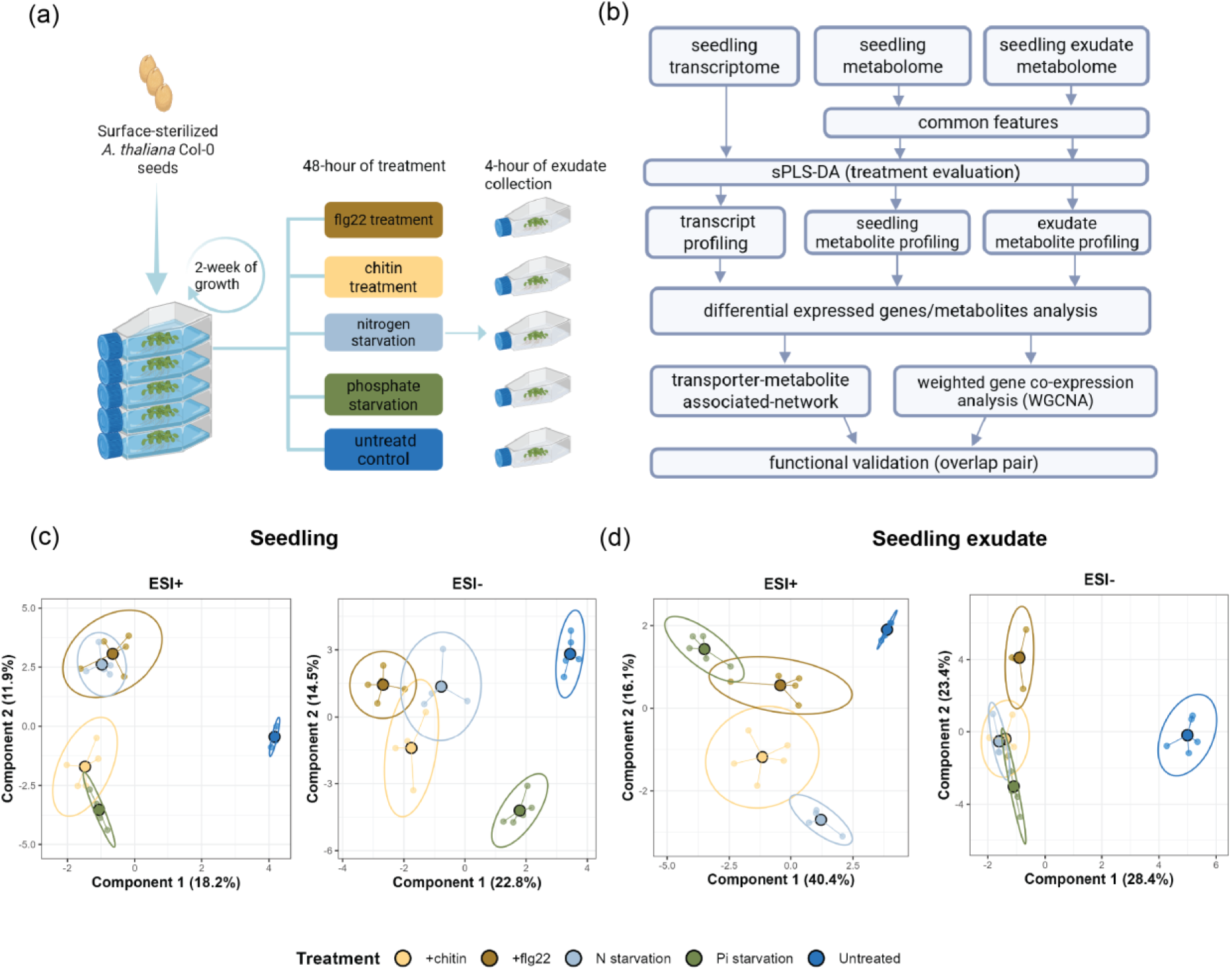
Metabolic profiling of Arabidopsis seedling and seedling exudates under different treatments. (a) Schematic illustration of Arabidopsis seedling exudation collection. Col-0 seedlings were grown hydroponically for 2 weeks in cell culture boxes before transferring fresh media with 1 µM flg22, 0.1 mg/mL chitin, nitrogen starvation, and phosphate starvation for 48 hours with carbenicillin. Exudates were collected in sterile water in 4 hours, and metabolites from both seedling tissues and exudates were extracted and analyzed by LC-QToF-MS. (b) Data analysis workflow of seedling transcriptome, seedling metabolome, and seedling exudate metabolome. (c) Sparse Partial Least Squares-Discriminant Analysis (sPLS-DA) score plots of 2-week-old seedlings after 48-hour treatment with flg22, chitin, nitrogen and phosphate starvation and 4-hour of exudation. (d) sPLS-DA scores plots of metabolic features in seedling exudates collected for 4-hour after 48-hour treatments with flg22, chitin, nitrogen and phosphate starvations. Five biological replicates per treatment. The ellipses represent a 95% confidence interval (CL). Centroids are indicated for each cluster of treatments. Colors represent different treatments, including untreated Arabidopsis Col-0 (hereafter referred to as untreated control).

To determine whether the metabolic changes induced by each treatment differ between the seedlings and exudates, we carried out metabolomics analysis of Arabidopsis seedling and exudates in both positive (ESI+) and negative (ESI-) electrospray ionization modes. In seedling extracts, we detected 1,632 metabolic features in the negative mode and 1,795 features in the positive mode. The seedling exudate samples yielded a similarly rich but distinct chemical profile, with 1,576 features in negative mode and 2,536 features in positive mode. To evaluate how the treatments altered these metabolomes, we performed supervised sparse partial least squares discriminant analysis (sPLS-DA) (Lê Cao *et al*., 2011) a supervised method suited to data sets with many more features than samples, which selects the features that best discriminate the treatments. For the seedlings, the sPLS-DA performed on ESI+ mode data discriminated among most predefined treatment groups, with the first component explained 18.2% of the total variance in the dataset (Figure 1c), although flg22-treated and nitrogen-starved seedlings showed limited separation and partially overlapped. In ESI– mode, the treated seedlings more clearly discriminated from untreated controls, with the first component capturing 22.8% of the variance (Figure 1c). These results indicate that the metabolic profiles associated with each stress condition were sufficiently distinct, although flg22 elicitation and N deprivation gave partly similar responses in the ESI+ captured metabolome.

In the exudates, the treatments induced more pronounced differences. In ESI+ mode, the first sPLS-DA component accounted for 40.4% of the variance and provided clear discrimination among exudates from all four treatments as well as control seedlings (Figure 1d). This shows that each treatment led to a characteristic exudate metabolic profile. In ESI– mode, the first component explained 28.4% of the variance and largely separated all exudates from the different treatments from the control group (Figure 1d). The profiles of chitin-treated, phosphate-starved, and nitrogen-starved exudates were more similar (no clear between-group separation), whereas the flg22-induced exudate profile remained distinct. In summary, our results demonstrate that both seedlings and their exudates undergo significant metabolic changes in response to elicitor treatment and nutrient starvation, and that the exudate profiles exhibit more pronounced, treatment-specific differentiation. This suggests that seedling exudation is a highly selective process, actively tuned to external stimuli.

### Treatment-specific changes in metabolic classes

Next, we set out to annotate the detected metabolite features in both seedlings and exudates to determine their chemical classes. Using the CSI: FingerID tool (Dührkop *et al*., 2021) combined with the Natural Products Classifier (NPC) deep-learning approach (Kim *et al*., 2021) we assigned each feature to a broad chemical ontology. Through this analysis, we classified 888 metabolite features from control exudates and 716 features from control seedling extract into major compound classes (Supplementary Table 1). For both seedling extracts and exudates, the major chemical classes of metabolites fell into the categories of amino acids/peptides and alkaloids (Figure S1). Notably, the third most abundant classes of metabolites differed between seedlings and exudates: in seedling extracts, shikimate and phenylpropanoid derivatives were prominent, whereas in exudates, fatty acids constituted the next major group (Figure S1). The comparison indicates that while seedlings and exudates share an abundance of nitrogen-containing metabolites (amino acids/peptides and alkaloids), exudates are relatively enriched in lipids, while seedlings contain more phenylpropanoid-related compounds.

We then examined how each stress treatment affected the profiles of metabolic feature class of seedlings versus exudates. In seedlings, all four treatments led to a slight increase in the number of annotated metabolic features across most classes, resulting in a modestly higher total metabolite count compared to untreated controls, i.e. elicitors (flg22, chitin) and nutrient starvation (-N, -Pi) broadened the spectrum of detectable metabolites in seedlings, although the shifts were relatively small and distributed across various chemical classes. In the exudates, however, the treatments induced more pronounced and selective changes. Flg22 elicitation caused a broad expansion of the exudate metabolome: the total number of annotated exuded features increased, with notable rises in several classes, including amino acids/peptides, shikimate/phenylpropanoid compounds, and fatty acids (Figure S1a). This indicates that bacterial-like immune elicitation drives a general boost in exudate diversity, particularly enriching nitrogenous metabolites, phenylpropanoids and lipids. Chitin treatment and nutrient starvation (−N or −Pi), on the other hand, showed a different pattern, in which the overall number of exudate metabolite features was reduced compared to the control. However, despite this overall decrease, one class of metabolites, namely amino acids/peptides, consistently increased in exudates under chitin and nutrient starvation (Figure S1b–d). This selective enrichment of amino acid-related compounds (even as total features declined) hints that the seedlings compensate for certain stresses by preferentially releasing more nitrogen-rich metabolites into their environment.

### Distinct metabolic responses in Arabidopsis seedlings and their exudates under stress treatments

To pinpoint the individual metabolites that were altered by each treatment in seedlings and exudates, we implemented a comprehensive metabolite annotation pipeline. First, we performed feature-based molecular networking (FBMN) via the GNPS platform by matching our MS/MS spectra against public spectral libraries and clustering features into molecular networks based on spectral similarity (Nothias *et al*., 2020).This step provided putative IDs for known compounds and highlighted groups of related metabolites. Secondly, we cross-referenced the MS/MS spectra against an in-house Arabidopsis seedling spectral library (Theodorou *et al*., 2025) using MS-DIAL (Tsugawa *et al*., 2015), yielding additional identifications for features corresponding to known Arabidopsis metabolites. As a third step, for features remaining unidentified by library searches, we calculated their molecular formulas and predicted chemical ontologies using in silico tools (SIRIUS and CSI: FingerID). In total, we annotated 272 metabolites in seedlings and exudates, of which 22 were confirmed with authentic standards (MSI level 1) and 250 were putatively annotated by spectral library matching (MSI level 2) (Supplementary Table 2).

In seedlings, each treatment induced a distinct pattern of metabolic changes. Among all stresses, flg22 elicitation had the strongest impact, with 43 metabolites showing an increase in abundance and five metabolites a decrease (Figure 2a). Many of the flg22-upregulated compounds in seedlings belonged to the amino acid/peptides class (including several dipeptides and tripeptides), along with notable increases in glucosinolates (GLS) (Figure S2). In contrast, chitin treatment caused the fewest changes in seedling metabolites, with only five features significantly higher and seven lower than in controls (Figure 2a; Figure S2b). The nutrient deprivation treatments had intermediate effects. Under phosphate starvation, 16 metabolites - mainly phenylpropanoid derivatives and GLS - accumulated to higher levels, whereas three metabolites decreased in level (Figure S3a). Nitrogen starvation led to a significant increase in 12 metabolites and a decrease in eight metabolites (Figure S3b).

**Figure 2.**
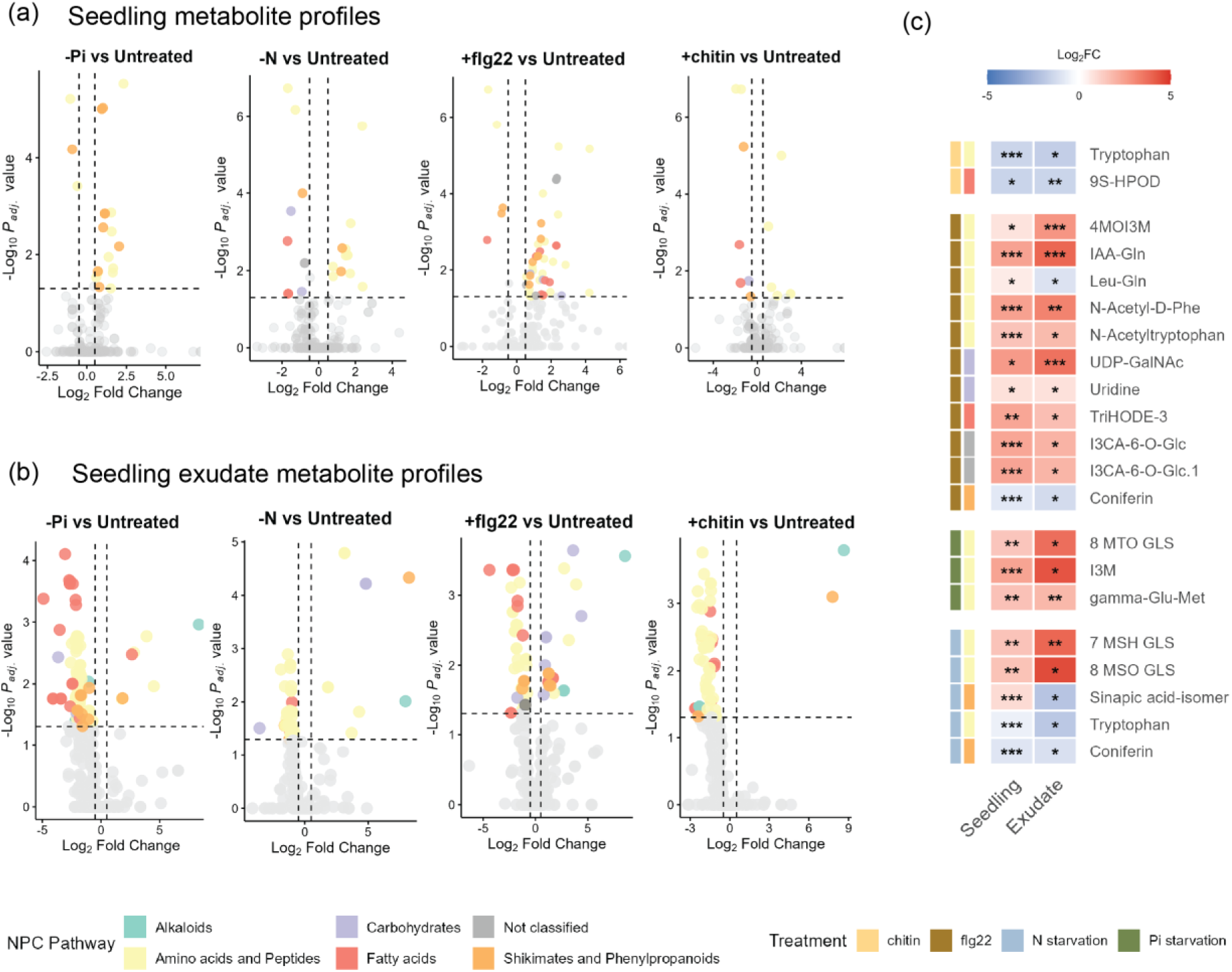
Distinct metabolites and differential response patterns in (a) seedling and (b) seedling exudate from different treatments. Volcano plots showing differentially responding metabolites (decreased and increased) under phosphate starvation, nitrogen starvation, flg22-treated, and chitin-treated conditions. Each dot from different colors represents one metabolite categorized by Natural Products Classifier (NPClassifier) at pathway level (Alkaloids, Amino acids and Peptides, Carbohydrates, Fatty acids, Shikimates and Phenylpropanoids). (c) Heatmap showing the mean value of log2FC for differential response metabolites shared in both seedling and seedling exudate and grouped by NPC ontology. Statistically significant between each treatment and untreated control is indicated by asterisk: * adjusted P < 0.05, ** adjusted P <0.01, *** adjusted P < 0.001. 9S-HPOD (9S-Hydroperoxy-10E,12Z-octadecadienoic acid); 4MOI3M (4-Methoxyglucobrassicin); IAA-Gln (N2-[2-(1H-Indol-3-yl)acetyl]-L-glutamine); Leu-Gln (L-Leucyl-L-glutamine); N-Acetyl-D-Phe (N-Acetyl-D-phenylalanine); UDP-GalNAc (Uridine-5-diphospho-*N*-acetylgalactosamine); TriHODE-3 ((Z)-6,9,10-Trihydroxyoctadec-7-enoic acid); I3CA-6-O-Glc (Indole + 1O, 1carboxy, O-Hex); 8MTO GLS (8-methylthiooctyl glucosinolate); I3M (Glucobrassicin); 7MSH GLS (7-methylsulfinylheptyl glucosinolate); 8MSO GLS(8-methylsulfinyloctyl glucosinolate).

The exudate metabolome responded even more dramatically and selectively to the treatments. Phosphate starvation provoked the largest shift in exudate composition, primarily by suppressing metabolite release: 78 exuded features dropped significantly in abundance, while nine increased (Figure 2b). The metabolites whose exudation was most reduced under phosphate starvation were predominantly from the amino acids/peptides class, especially dipeptides, followed by a subset of fatty acids (Figure S3b). Nitrogen starvation showed a similar trend of broadly diminished exudation, though less extreme: 29 metabolites decreased in level, and seven increased relative to controls (Figure 2b; Figure S3a). Many of the exudate features absent under nitrogen starvation were also dipeptides. Notably, despite the general reduction in exuded compounds under nutrient starvation, we observed a few GLS that were increased in exudates under both nutrient starvation conditions (Figure S3a, S3b). Flg22 treatment induced the greatest number of new or enhanced exuded metabolites; 19 features significantly rose in abundance upon flg22 exposure. By comparison, chitin treatment had a very small impact on exudate composition, with only two metabolites showing increased levels. Both flg22 and chitin caused some metabolites to decrease in exudates (Figure 2b); most of these were annotated (MSI level 2) as small peptides and fatty acids (Figure S2a, S2b; Supplementary Table 2).

Our data reveal that the metabolites affected by a given treatment were largely distinct between seedling and exudates, highlighting a selective allocation of metabolites to the external environment. The overlap between internal and external metabolic responses was generally small, with a couple of notable exceptions (Figure 2c). Under flg22 treatment, we found about 11 metabolites whose abundance increased significantly in both seedlings and exudates (Figure S2). Based on MSI level 1–2 annotations, this shared response to flg22 included five small peptides, several nucleosides, and representatives of the fatty acid and phenylpropanoid classes - indicating that flg22 triggers certain core metabolites to accumulate inside the plant and simultaneously be exported. Under phosphate and nitrogen starvation, we identified eight metabolites that responded to both seedlings and exudates, primarily belonging to GLS, shikimate pathway intermediates, and phenylpropanoids (Figure 2c). Apart from these overlaps, the sets of metabolites altered in seedlings versus exudates were mostly non-overlapping. This divergence suggests that plants modulate their metabolism and exudation outputs rather independently, likely prioritizing different compounds for retention or secretion under different stress conditions.

### Distinct transcriptomic responses in Arabidopsis seedlings under stress treatments

We generated bulk RNA-seq profiles for seedlings under each treatment (three biological replicates per condition). Multivariate analysis showed that transcriptome profiles cluster by treatment (Figure S4a), indicating reproducible transcriptional states under flg22, chitin, −N, and −Pi. Differential expression analysis (DESeq2; adjusted P < 0.05; |log2FC| ≥ 0.5) identified extensive reprogramming under flg22 (≈1,824 up- and 1,046 down-regulated genes relative to untreated), followed by −N (1,162 up, 1,304 down) and −Pi (978 up, 1,115 down), whereas chitin induced fewer DEGs (∼399 total) (Figure S4b).

To characterize the functional landscape of differentially expressed genes, we performed KEGG enrichment analysis on up- and down-regulated gene sets using a stringent cutoff (|log2FC| ≥ 1; adjusted P < 0.05) (Figure S4; Figure S5). Across flg22, −N, and −Pi, enriched categories included biosynthesis of secondary metabolites and phenylpropanoid biosynthesis, while photosynthesis was prominently represented among down-regulated pathways (Figure S4c). In addition, each perturbation exhibited distinct pathway enrichment patterns: flg22 included enrichment of tryptophan metabolism and linoleic acid metabolism, −N included enrichment of glutathione metabolism and additional central metabolic processes (e.g., carbon metabolism and pentose phosphate pathway), and −Pi included enrichment of sesquiterpenoid and triterpenoid biosynthesis alongside secondary metabolism-associated categories (Figure S4c). Thus, immune elicitation and nutrient starvation trigger both shared and treatment-specific transcriptional programs, with repeated involvement of secondary metabolism and transport-related functions (Figure S4d). This independent but concurrent enrichment of these two categories suggested that transcriptional response involves coordinated regulation of both metabolite biosynthesis and the machinery of their transport. We therefore constructed a transporter expression atlas of all DEGs annotated with transporter activity across entire Arabidopsis transporter families (based on ARAMEMNON, plant membrane protein database), mapping their expression patterns at each treatment condition (Figure 3a).

**Figure 3.**
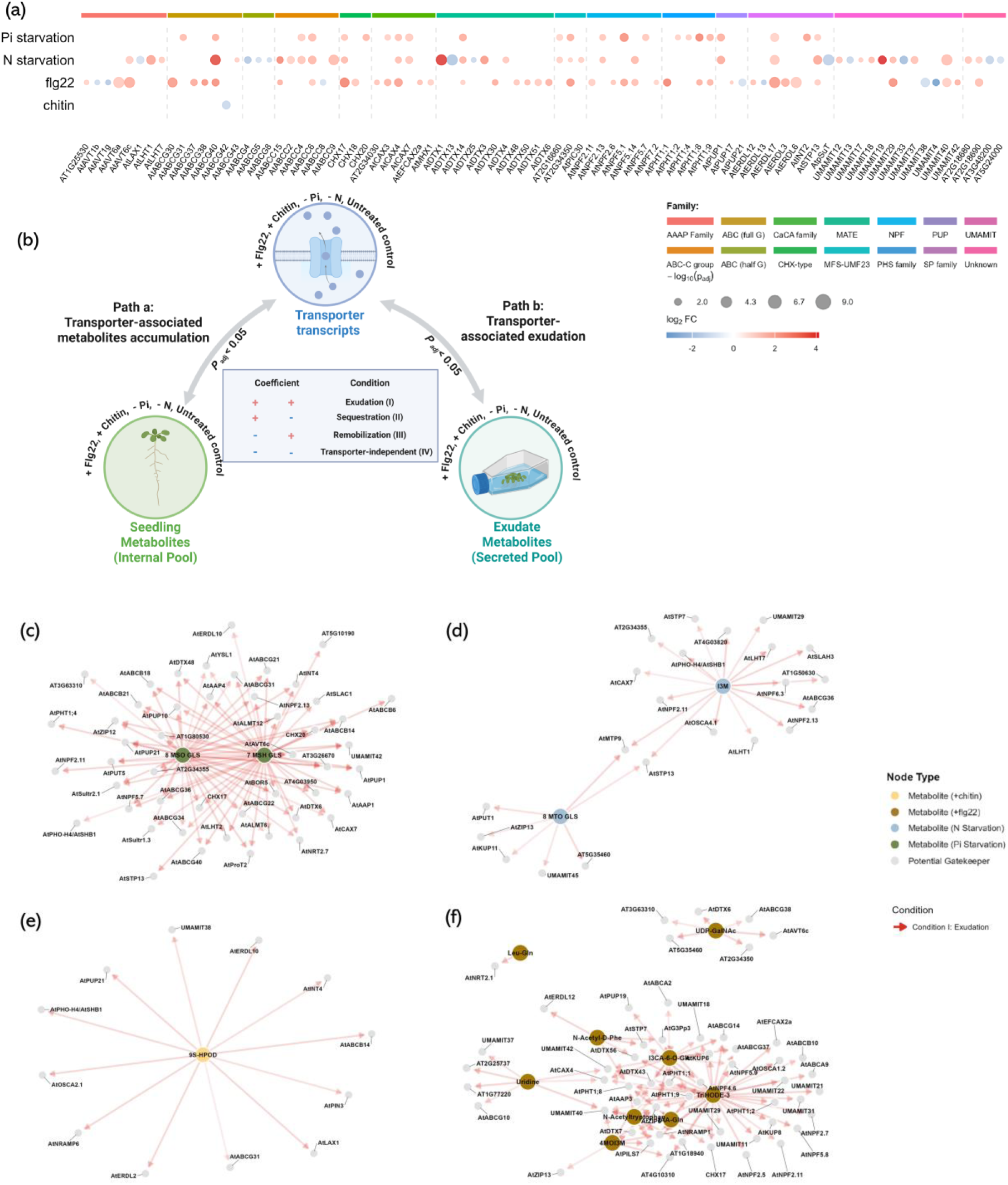
Networks illustrating associated seedling metabolite-transporter-exudate integrated data from seedling metabolite profiles, transporter transcript profiles, and seedling exudate metabolite profiles at each treatment condition (+chitin, +flg22, N starvation, Pi starvation). (a) Dot heatmap showing the significantly expressed transporter genes grouped by transporter family under each treatment with absolute log2 fold change (|log2 FC|) ≥ 1 and adjusted P < 0.05. (b) Illustration of structural equation modelling (SEM) for identifying significantly associated metabolite-transporter pairs involved in the exudation process. The model consists of Path a (seedling metabolite-to-transporter transcript; transporter transcript = a ⋅ seedling metabolite + ε_1_) and Path b (transporter transcript-to-exudate metabolite; exudate metabolite = b ⋅ transporter transcript + c′ ⋅ seedling metabolite + ε_2_). (c)-(f) Networks represent significant metabolites-transporters associations under each treatment condition. Red edges signify Condition I: Exudation, characterized by positive Path a and Path b coefficients; transporter-metabolite pairs with both path a and path b remaining significant after Benjamini-Hochberg correction across all the tests within each treatment (adjusted P < 0.05) and a non-significant direct path c′ (P > 0.05) are shown. Different colors of nodes represent common metabolites in each treatment and transporters function as potential gatekeepers in exudation process.

### Associated networks between transporter expression and metabolites in seedling and seedling exudates

The co-enrichment of metabolite biosynthesis and transporter activity in KEGG and GO terms, combined with the differential abundant metabolites and differential expressed transporters in seedlings and exudates, raised a central question: Do those changes we observed in exudates resulting from the change of transporter-mediated exudation of intracellular metabolites to the rhizosphere and phyllosphere under stress conditions? Having established that treatment-induced changes in exudates were largely distinct from those within seedlings, we next asked whether treatment-induced transporter expression could explain the intracellular and exudate metabolite pools. To identify such directed seedling metabolite-transporter-exudate relationships, we applied structural equation modelling (SEM)-based mediation analysis, which is an effective tool combining factor analysis and multiple regression analysis that allows us to investigate causal relationship between observed and latent variables (Rosseel, 2012; Stein *et al*., 2017; Igolkina & Samsonova, 2018) under each of the treatment (Figure 3b). For each combination of transporter gene and treatment-specific metabolite, a two-equation mediation model was fitted: 1) Transporter transcript = a ⋅ seedling metabolite + ε_1_ ; 2) Exudate metabolite = b ⋅ transporter transcript + c′ ⋅ seedling metabolite + ε_2_. To visualize these patterns, we constructed stress-specific common metabolites shared by seedling and exudate networks (Figure 2c; Figure 3c-f) where nodes represent transporter genes or metabolites, and edges connect pairs with high positive (red edges; Condition I: Exudation; Figure 3b) associations. These network diagrams reveal clusters of co-varying transporters and metabolites in each condition.

### Linking stress-specific transcriptomic modules to metabolite profiles in seedlings and seedling exudates

To complement the individual transporter-metabolite relationships identified by SEM, we used Weighted Gene Co-Expression Network Analysis (WGCNA) to identify co-regulated gene modules associated with metabolite variation in both seedlings and seedling exudates under different treatments. WGCNA was used to group genes into co-expression modules representing sets of genes with coordinated expression patterns and correlated the co-expression modules with treatments (Figure S6). Modules darkgrey and darkred were positively associated with flg22, darkorange2 and blue with both nitrogen and phosphate starvation, and grey60, lightyellow and floralwhite with the untreated control (Figure S6).

Next, we correlated each module’s eigengene with metabolite abundances to link co-expression structure to chemical variation. This revealed 80 significant module-metabolite correlations in seedlings (18 modules, 80 annotated metabolites; Supplementary Table 4) and 55 in exudates (14 modules, 55 metabolites; Supplementary Table 4). In seedlings, modules aligned with broad metabolite classes. For example, modules darkolivegreen, brown4, darkmagenta, darkslateblue are positively associated with multiple alkaloids (e.g. coumaroyl agmatine, feruloyl agmatine-2, and phenylpropanoid amide-1) while opposing module black and floralwhite show inverse correlations with the same compounds (Figure 4a). Other modules (darkgrey and darkorange2) are enriched for amino acid and peptides (e.g. glucosinolates, glutathione and small peptides) and carbohydrates, whereas module red and mediumpurple3 show negative correlation with same compound. By contrast, the exudate metabolite associations were more focused, reflecting selective export. The nutrient-response modules mediumpurple3, blue, black, and darkorange2 show strong positive correlations with several exuded glucosinolates (GLS), while the flg22-induced module darkgrey show positively link to seedling GLS but negatively link to exuded GLS and small peptides (Figure 4b). Other modules displayed inverse relationships (e.g. module floralwhite, red, lightyellow, and grey60). These patterns indicate that each stress-associated transcript module corresponds to distinct metabolite outputs, and they pinpoint the immune (flg22) and nutrient (–N/–Pi) modules as drivers of specific exudation profiles.

**Figure 4.**
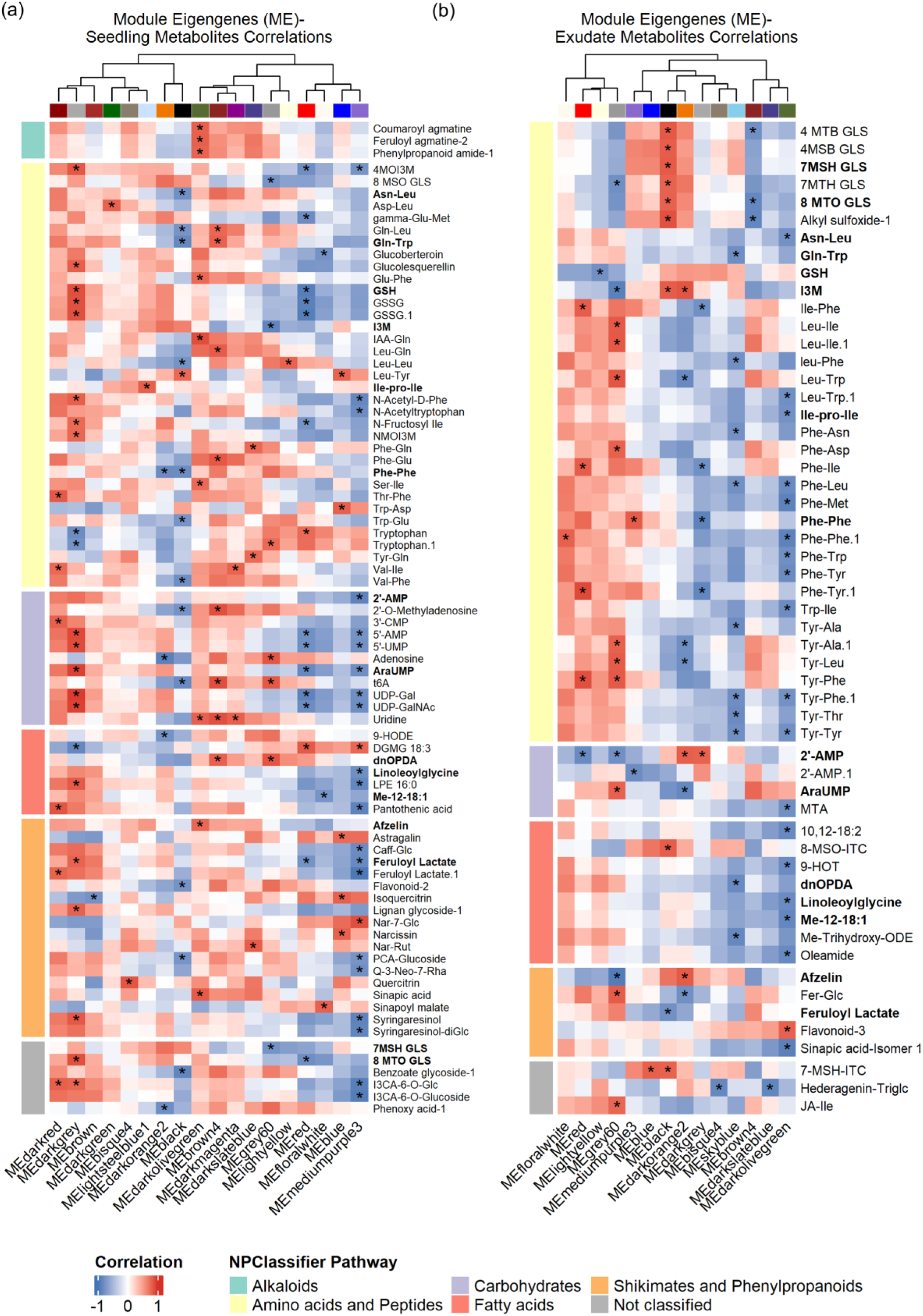
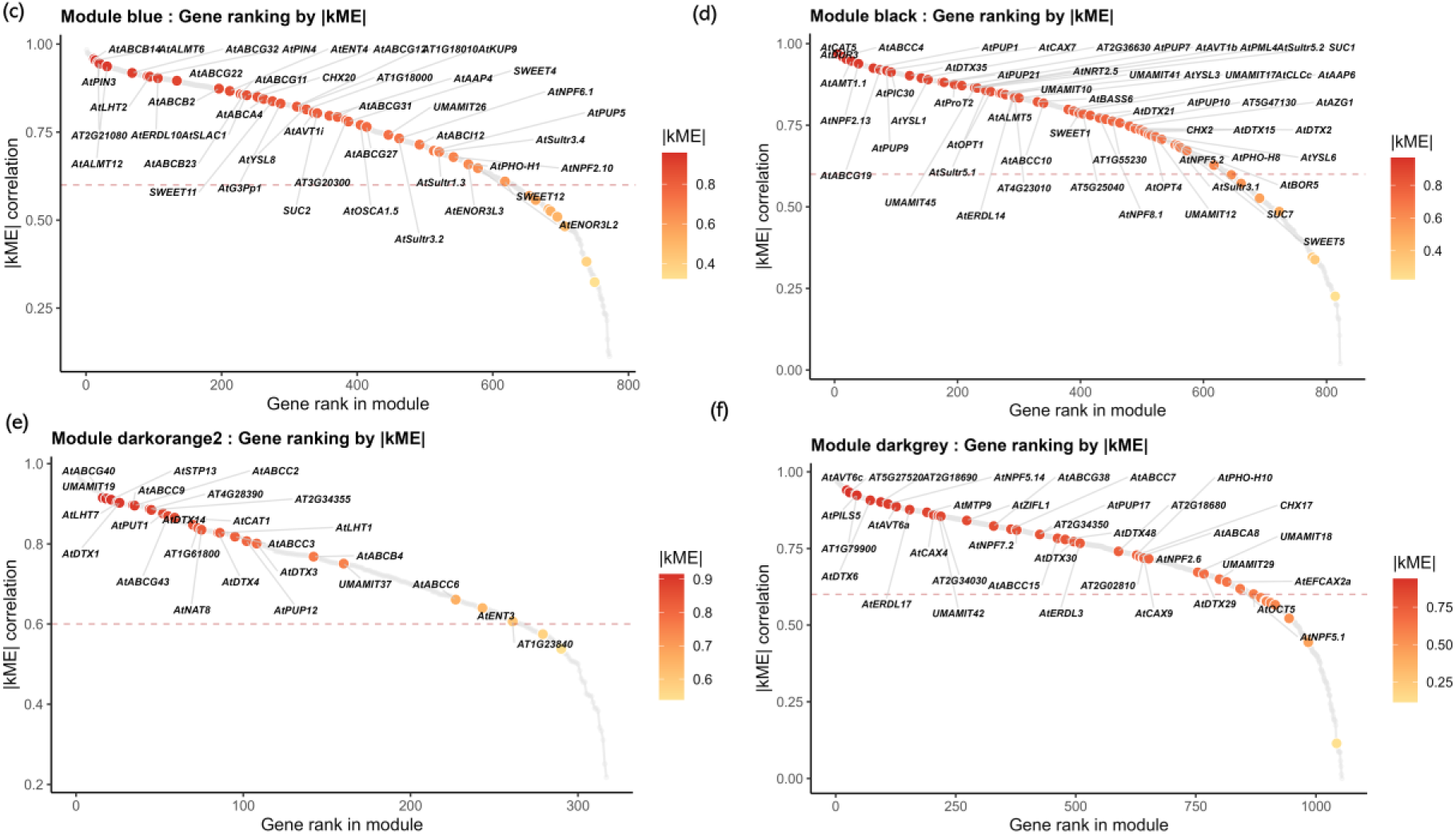
Integration analysis of gene co-expression module eigengenes (ME) and exudate metabolite profiles reveals transporter-metabolite association. (a) Heatmap of correlation between module eigengenes from WGCNA and seedling metabolite profiles, with significance assessed by Spearman’s rank correlation coefficient |rho| ≥ 0.4 and adjusted P (Benjamini-Hochberg FDR) ≤ 0.2. Metabolites are categorized by Natural Products Classifier (NPClassifier) at pathway level (Alkaloids, Amino acids and Peptides, Carbohydrates, Fatty acids, and Shikimates and Phenylpropanoids). Common metabolites in both analyses were bold. (b) Heatmap of correlation between module eigengenes from WGCNA and seedling exudate metabolite profiles, with significance assessed by Spearman’s rank correlation coefficient |rho| ≥ 0.4 and adjusted P (Benjamini–Hochberg FDR) ≤ 0.2. Red color represents positively high correlation, and blue color represent negatively correlation. (c) - (f) Gene ranking of transporter-enriched module blue, black, darkorange2, and darkgrey by computing module eigengene membership (kME) values. Transporter genes were labelled. Threshold was set |kME| > 0.6.

To interpret biological functions in module-metabolite analysis, we performed GO and KEGG enrichment analyses for modules shared in both seedling and exudate analysis (Supplementary Table 5). Interestingly, module blue, black, darkorange2, and darkgrey are enriched for transporter- and barrier-related functions, including transporter activity, xenobiotic transmembrane transporter activity, ABC-type xenobiotic transporter activity, and transmembrane transporter activity (Supplementary Table 5). They are also enriched for specialized metabolism and defense-associated terms and pathways, including GLS biosynthetic process, biosynthesis of secondary metabolites, phenylpropanoid biosynthesis, and glutathione metabolism, together with response terms including response to external biotic stimulus, response to starvation, and cellular response to nutrient levels, and the enzymatic category peroxidase activity (Supplementary Table 5). Thus, those transcriptional modules identified in Figure 4 are functionally enriched for both transport-related and specialized metabolism programs (Figure 4c-f).

To evaluate the transporter-metabolite pairs independently identified by both SEM and WGCNA, we examined published evidence for the shared candidates recovered under each treatment (Figs 3c–f, 4c–f, S7; Table S6). We classified the evidence supporting 22 candidate pairs into three levels (Table S7): Level 1, experimental demonstration that the transporter recognizes the exact metabolite; Level 2, experimental evidence for transport of the corresponding metabolite class; and Level 3, support based on the function of the transporter family or transport of structurally related substrates. Eight of the 22 pairs had Level 1 support, including associations of the GLS importers GTR1 (NPF2.10) and GTR2 (NPF2.11), and the GLS exporter UMAMIT29, with specific GLS, as well as GTR1 with JA-Ile (Nour-Eldin *et al*., 2012; Saito *et al*., 2015; Xu *et al*., 2023). Six pairs had Level 2 support, including associations of the dipeptide transporters NPF8.1 and NPF5.2 with dipeptides (Karim *et al*., 2007; Komarova *et al*., 2008), whereas eight had Level 3 support. Other candidates included transporters previously associated with tripeptides, nucleosides, nucleobases, fatty acids and flavonoids, including ABCC1, ABCC3, OPT1, ENT3, PUP1, ABCG11 and DTX35 (Gillissen *et al*., 2000; Panikashvili *et al*., 2007; Traub *et al*., 2007; Song *et al*., 2010; Thompson *et al*., 2010; Lubkowitz, 2011; Brunetti *et al*., 2015). Overall, 14 of the 22 shared candidate pairs were supported by experimental evidence for transport of either the exact metabolite or its compound class. The remaining candidates represent plausible associations for further functional investigation. By leveraging the dataset, researchers can flexibly query the data to identify putative transporter-metabolite associations.

### UMAMIT29 is key for GLS exudation under stress treatments

To evaluate the physiological relevance of the transporter-metabolite relationships identified by our network analyses, we selected UMAMIT29 for genetic and biochemical validation. UMAMIT29-GLS pairs ranked among the top candidates in both the network-based association and module-metabolite correlation analyses (Fig. S7c). Because UMAMIT29 can be functionally expressed in *Xenopus laevis* oocytes (Xu *et al*., 2023), we could test these predictions by integrating comparative metabolomic profiling of Col-0 and *umamit29* with untargeted substrate screening in oocytes.

UMAMIT29 transcript abundance was strongly increased by flg22 and nitrogen starvation and moderately increased by phosphate starvation (Fig. 5a), indicating that its expression responds to both elicitation and nutrient stress. To compare the metabolic responses of Col-0 and *umamit29*, we performed LC-MS profiling of mutant seedlings and seedling exudates under the same four treatments used for Col-0. PCA showed treatment-dependent variation in the *umamit29* seedling metabolome, with PC1 and PC2 explaining 26.6% and 12.8% of the total variation, respectively (Fig. S8a). Treatment separation was more pronounced in exudates, particularly under nitrogen starvation, with PC1 and PC2 explaining 45.9% and 18.3% of the variation, respectively (Fig. S8b). Nitrogen starvation elicited the largest response in *umamit29* exudates, characterized predominantly by reduced GLS abundance. Phosphate starvation affected a smaller set of GLSs, nucleotides and other metabolites, whereas flg22 mainly increased phenylpropanoid glycosides and chitin caused comparatively few changes (Fig. S8c,d).

**Figure 5.**
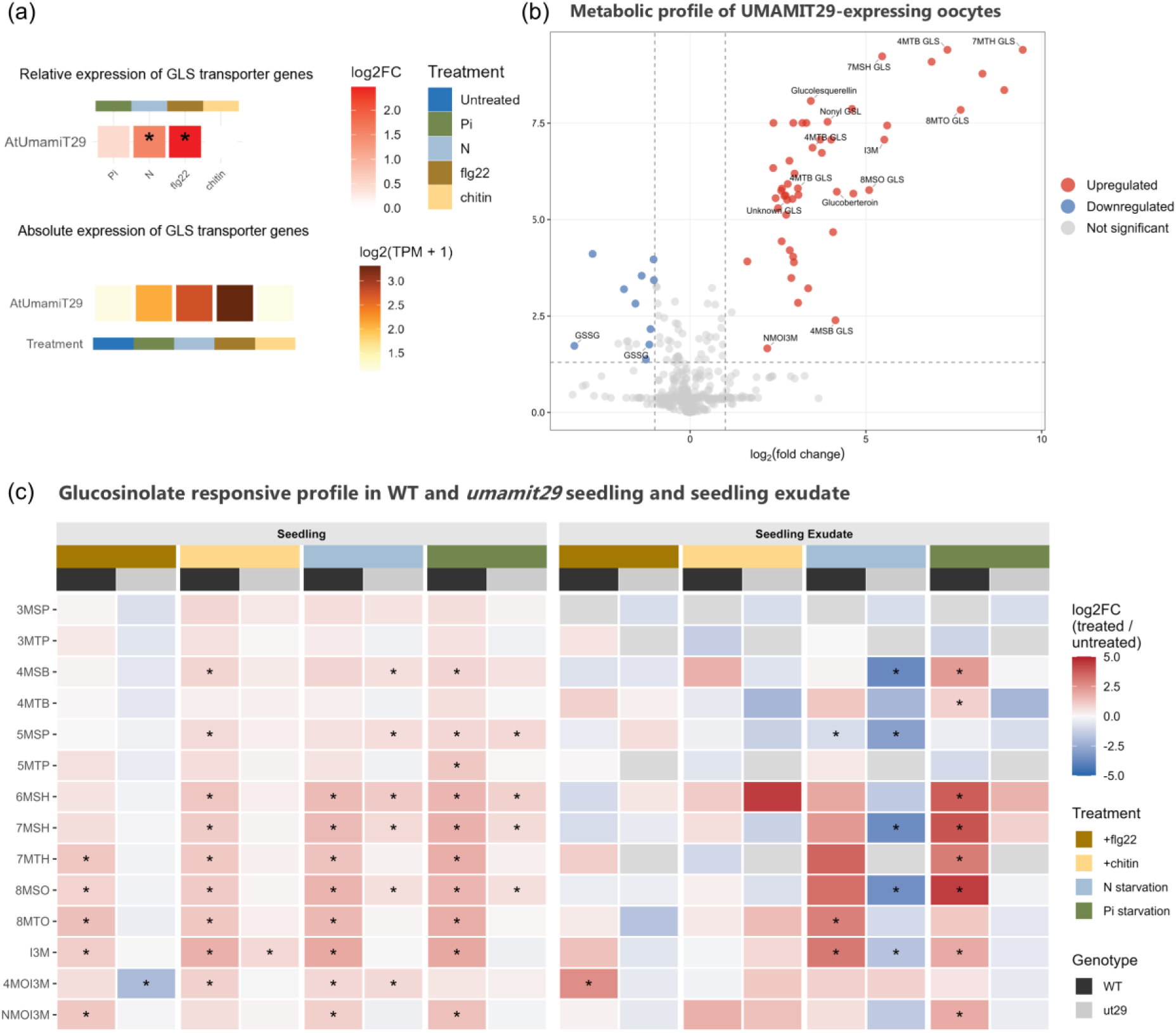
(a) Absolute and relative expression profiles of GLS exporter UMAMIT29. The colors of heatmap represent as log2(TPM+1) and log2 fold change. Statistically significant between each treatment and untreated control is indicated by asterisk: * adjusted P < 0.05. (b) Metabolic profile of UMAMIT29-expressing oocytes. Each point represents a metabolite feature detected in oocytes. The x-axis shows the log2 fold change in intracellular feature abundance between UMAMIT29-expressing and mock oocytes, and the y-axis shows - log10(adjusted P value). Red points indicate features that were present in the plant extract and increased in UMAMIT29-expressing oocytes (log2 fold change ≥ 2 and adjusted P ≤ 0.05). Blue points indicate features that were present in the plant extract but reduced in UMAMIT29-expressing oocytes (log2 fold change ≤ 0.5 and adjusted P ≤ 0.05). Grey points indicate features that did not meet these criteria. Annotated features are labelled. Statistical significance was assessed using t-tests followed by adjustment for multiple testing. n=4. (c) Glucosinolate response to immune elicitors and nutrient starvation in WT and *umamit29* seedlings and seedling exudates. The color scale represents the log2 fold change (treatment/untreated control). The heatmap shows the log2 fold change (treated/untreated) of individual glucosinolate after flg22, chitin, nitrogen starvation, and phosphate starvation. Red and blue colors denote increased and decreased levels, respectively. Asterisks mark significant differences between treated and untreated samples within a genotype (adjusted P < 0.05). Grey cells, not detected. n=5. 3MSP (3-methylsulfinylpropyl); 3MTP (3-methylthiopropyl); 4MSB (4-methylsulfinylbutyl); 4MTB (4-methylthiobutyl); 5MSP (5-methylsulfinylpentyl); 5MTP (5-methylthiopentyl); 6MSH (6-methylsulfinylhexyl);7MSH (7-methylsulfinylheptyl); 7MTH (7-methylthioheptyl); 8MSO (8-methylsulfinyloctyl); 8MTO (8-methylthiooctyl); I3M (indol-3-ylmethyl); NMOI3M (N-methoxyindol-3-ylmethyl); 4MOI3M (4-methoxyindol-3-ylmethyl) glucosinolate.

We directly compared the treatment responses of Col-0 and *umamit29* across 128 metabolites annotated with level 1 or 2 confidence and detected in both genotypes. For each metabolite, the log2 fold change relative to the untreated control was calculated within each genotype, separately for seedlings and exudates under each treatment. This comparison distinguished metabolites responding in Col-0 only, *umamit29* only, both genotypes or neither genotype, while also resolving the direction and magnitude of their responses (Fig. S8e). Among metabolites responding in both genotypes, GLSs showed the strongest genotype-dependent divergence, particularly long-chain aliphatic GLSs in exudates under nutrient starvation. These GLSs generally increased in Col-0 exudates but showed attenuated or opposite responses in *umamit29*.

To identify metabolites directly transported by UMAMIT29, we performed an untargeted uptake assay in *Xenopus laevis* oocytes. To provide a chemically complex substrate environment that more closely reflects the plant metabolome, Arabidopsis seedling extract was used as a mixed substrate pool (Theodorou *et al*., 2025). After a 1-h uptake, intracellular LC-MS features were compared between UMAMIT29-expressing and mock oocytes (Figure 5b). Several features that accumulated to significantly higher levels in UMAMIT29-expressing oocytes were annotated as glucosinolates, including 4MTB, 7MTH, 7MSH, 8MTO, 8MSO, I3M, glucolesquerellin, nonyl glucosinolate and glucoberteroin. Features assigned to other metabolites also showed higher abundance. However, glucosinolates were the most prominent class among the annotated candidate substrates. The accumulation of multiple structurally distinct glucosinolates indicates that UMAMIT29 can transport a range of glucosinolates from a complex substrate mixture.

We quantified GLS in seedlings and exudates of Col-0 and *umamit29* in two independent experimental batches. Although absolute metabolite abundance in exudates varied between batches, the overall response patterns were consistent (Figs S9–S12). Figure 5c presents data from the batch used for metabolomic profiling, allowing direct comparison between the targeted and metabolomic datasets. Nitrogen and phosphate starvation increased several GLS in Col-0 seedlings and exudates, including 6MSH, 7MSH, 7MTH, 8MSO, 8MTO, I3M and NMOI3M. The strongest genotype-dependent differences occurred under nitrogen starvation: exudation of 4MSB and 5MSP was significantly reduced in *umamit29*, while the induction of 7MSH, 8MSO and I3M observed in Col-0 exudates was abolished in the mutant (Fig. 5c). By contrast, GLS accumulated to similar levels in Col-0 and *umamit29* seedlings under nutrient starvation, indicating that their reduced abundance in mutant exudates was not attributable to lower intracellular accumulation. Responses to the elicitors were weaker. Flg22 and chitin increased several GLS in Col-0 seedlings, while flg22 increased 4-methoxyindol-3-ylmethyl GLS in exudates, consistent with the established role of indolic GLS in innate immunity (Clay *et al*., 2009). These responses were generally weaker in *umamit29* seedlings and varied among individual GLS in mutant exudates (Fig. 5c). Together, the comparative metabolomics, untargeted oocyte screen and targeted GLS analysis support a role for UMAMIT29 in the exudation of specific GLS, particularly under nitrogen starvation, and demonstrate that the module-metabolite association strategy can identify transporters involved in stress-responsive exudation.

## Discussion

### Exudation is actively tailored under stress

Exudation is tailored to the type of stress. Stress-induced changes in exudate composition have been reported repeatedly, and there is growing evidence that exudation is actively regulated rather than passive (Chai & Schachtman, 2022). Our paired seedling-exudate data extend these observations by showing, for the same plants, that exudate profiles are more treatment-specific than the internal metabolite pools from which they derive (Fig. 1c–d). Each perturbation (immune elicitors or nutrient deprivation) produced a distinct exudate chemical profile, supporting condition-specific control of metabolite release. For example, flg22 elicitation triggered a broad-spectrum exudation of phenolic metabolites (including putative lignans and flavonoid glycosides), aligning with reports that PAMP treatment elevates phenylpropanoid pathway products (Dong & Lin, 2021; Cabre *et al*., 2024; Theodorou *et al*., 2025). In contrast, nitrogen or phosphate starvation led to a narrower exudate profile: many di- and tripeptides were depleted from exudates, whereas certain glucosinolate breakdown products and flavonols were enriched (Fig. 2b). These nutrient-stress exudation patterns mirror known metabolic adjustments under nutrient starvation, such as increased glucosinolate and flavonol biosynthesis (del Carmen Martínez-Ballesta *et al*., 2013; PANT *et al*., 2015; Ziegler *et al*., 2016a; Hiruma, 2019; Chai & Schachtman, 2022; Theodorou *et al*., 2025). We interpret the divergence between seedling and exudate metabolomes as evidence of regulated transport controlling which compounds are exuded from the root. While other factors (e.g. metabolite stability in the medium or passive diffusion) can influence exudate composition, we observed a strong alignment between specific transporter expression modules and the secretion of their putative substrates, which suggests that transporter-mediated export is a major driver of stress-induced exudation.

Notably, we detected a substantial number of features annotated as dipeptides and tripeptides (MSI level 2) in exudates, many of which were strongly treatment-responsive (Figure S2–S3). Under flg22 elicitation, several small peptide features increased in seedlings, consistent with prior reports that specific stress-responsive dipeptides can function as signalling molecules (Moussaieff *et al*., 2013; Thirumalaikumar *et al*., 2021; Minen *et al*., 2023). By contrast, under nutrient starvation, exudation of small peptide-like features was reduced, consistent with active retention and/or reutilization of nitrogen-rich metabolites when nutrients are limiting (Minen *et al*., 2023). Lipid-derived metabolites exhibited stimulus-specific exudation patterns. For example, several oxylipin (oxygenated fatty acid) derivatives were enriched in exudates upon flg22 elicitation but were strongly reduced under chitin or phosphate starvation (Figure S2). Given that free fatty acids and oxylipins in exudates can inhibit pathogens and modulate soil microbial communities (Chaturvedi *et al*., 2008; Kachroo & Kachroo, 2009; Lombardi *et al*., 2018; Rosa *et al*., 2022), their selective release under flg22 elicitation supports export of lipids to defense-associated exudation. While a substantial fraction of the exudate metabolome features remained unannotated, the significant changes both primary and specialized metabolites in exudates across treatments highlight that plants dynamically adjust the entire exometabolic space for stress responses and imply that tight coordination between metabolic reprogramming and membrane transport are needed to achieve spatially and temporally appropriate metabolite release during environmental challenge. Our extraction and reversed-phase LC-MS method favour polar and semi-polar metabolites; non-polar lipids, volatile compounds and very polar small molecules such as sugars, organic acids and inorganic ions are under-represented, so transporter associations for these compound classes could not be captured.

### SEM-based network and co-expression analysis reinforced the link between metabolic reprogramming and transport activity

To identify metabolite-transporter pairs underlying exudation process, two complementary strategies were applied to interrogate from different angles. SEM-based network modelling established directed paths in which transporter expression mediates the relationship between internal seedling metabolites and exudate metabolites, providing gene-level resolution of candidate secretion routes. WGCNA resolved stress-responsive transcription into discrete co-expression modules enabled coupling of secondary metabolism genes with transporters, consistent with the coordinated deployment of biosynthesis and export capacity. Integrating the co-expression module with metabolite abundances further showed that transcription tracks chemical outputs.

The most informative exudate-associated modules were the most transporter-rich. The flg22-induced module darkgrey was positively correlated with almost all metabolites in seedling (e.g. GLSs, glutathiones, small peptides, phenolic compounds and carbohydrates) and contained multiple transporters. Similarly, the nutrient-response module blue, black, darkorange2, and darkgrey—shared across nutrient limitation—showed strong positive correlations with several exuded GLS and related products and was enriched for core nutrient transporters (NRT1.1/CHL1, NRT1.7, AMT1.1, PUP1) alongside multiple candidate exporters (including UMAMIT family members and peptide/amide transporters). Together with the common transporters shared in both approaches, reinforcing that transport capacity is a defining feature of transcriptional programs linked to exudation.

Together, these results support a model in which stress-induced exudation is driven by integrated transcriptional programs that couple metabolic pathway activity with a coordinated transporter repertoire. Practically, these two approaches provide a systematic way to identify exporter candidates as the most likely regulators of stress-specific exudation signatures.

### UMAMIT29 controls exudation of GLS under stress conditions

UMAMIT29 emerged from both SEM-based network analysis and co-expression correlation analysis as a strong candidate exporter: it is a highly connected gene in the major immune-associated and mild nutrient-associated module darkgrey that correlates with I3M and 4MTB (Figure 3c; Supplementary Table 6). However, *umamit29* seedlings did not show reduced I3M exudation under flg22 elicitation. The *umamit29* mutant exuded significantly lower levels of multiple GLS than WT under nitrogen starvation, while internal seedling levels of these metabolites were comparable between genotypes (Figure 5c). These data support a role for UMAMIT29 in controlling export of a subset of GLS compounds in a stress-dependent manner. This interpretation is consistent with the metabolome and oocyte data: GLS responses diverged notably between *umamit29* and Col-0 (Figure S8e), and GLS were the most prominent class of candidate substrates taken up by UMAMIT29-expressing oocytes from a seedling extract (Figure 5b). The lack of a reduction in GLS exudation upon flg22 and chitin elicitation (and phosphate starvation) is consistent with a likely compensation by other transporters. This interpretation aligns with the presence of closely related UMAMIT exporters implicated in GLS transport (e.g., UMAMIT28, UMAMIT30, UMAMIT31) (Xu *et al*., 2023), suggesting functional redundancy and specialization within this clade. Moreover, transcriptional regulation is unlikely to be the only layer controlling exudation output. Post-transcriptional mechanisms, including transporter trafficking, membrane localization, and activation, could determine when a given exporter becomes rate-limiting, even when its transcript is induced. In addition, we sampled exudates at a single late time point (∼48 h) for each treatment, providing a snapshot of what is likely a dynamic process. Key exudation events may occur earlier, later, or transiently outside this window. Future work combining time-resolved exudate profiling with proteomics will enable the discovery of more causal transporter-metabolite associations.

In summary, our integrated approach provides a roadmap for systematically dissecting metabolite export in plants. Applying this multi-omics framework to diverse plant species, additional stress conditions, and more naturalistic soil environments will test the generality of these mechanisms and potentially uncover new transporter-metabolite relationships. Such knowledge has practical implications in understanding how plants control exudation could inform strategies to enhance beneficial root-microbe interactions or nutrient acquisition in crops.

## Methods

### Plant growth, treatment, and seedling exudate and seedling collection

Wild-type Arabidopsis thaliana (Col-0) seeds (5 mg/replicate) and *umamit29* (SALK_133129C) were surface-sterilized with 70% ethanol and 0.01% sodium hypochlorite for 10 min and wash with water for three times, stratified for four days at 4°C, and sown in 75 mL flasks containing 50 mL of 0.5× MS liquid medium (1% sucrose, 0.1% microagar). Seedlings were grown for 14 days at 21°C under continuous light (120 µE) with shaking speeds increasing from 50 to 70 rpm. Following growth, seedlings were washed and subjected to 48-hour treatments (n=5 per group) including chitin (0.1 mg/mL), flg22 (1 µM), phosphate starvation removed potassium phosphate monobasic from normal MS media. Nitrogen starvation media removed ammonium nitrate and potassium nitrate (substitute with Potassium sulfate) from normal MS media, all supplemented with 50 µg/mL carbenicillin to prevent bacterial contamination. To collect exudates, treated seedlings were washed and incubated in sterile water for 4 hours; 0.1 mM 2-propenyl glucosinolate was added to monitor potential tissue damage. Finally, seedlings and exudates were flash-frozen in liquid nitrogen and freeze-dried for three days prior to analysis.

### Metabolite extraction of seedling exudate and seedling extract for metabolite profiling

To prepare samples for LC-QToF-MS analysis, dried exudate residues were resuspended in 10% methanol (MeOH), sonicated, and partitioned using a dichloromethane (DCM):MeOH:H₂O (1:1:1, v/v/v) extraction; the resulting aqueous phase was filtered (0.22 µm), dried under nitrogen, and finally reconstituted in 3 mL of 5% MeOH containing 10 µM internal standards (ampicillin and glucosinalbin, pOHB). For seedling analysis, 100 mg of freeze-dried, homogenized tissue underwent three sequential extractions—twice with DCM/MeOH (3:1) and once with MeOH/H₂O (8:2)—using ultrasonication and centrifugation (3000 x g). The pooled supernatants were concentrated under nitrogen and resuspended in 20% MeOH containing 20 µM internal standards (ampicillin and pOHB) before final 0.22 µm filtration (Theodorou *et al*., 2025).

### Metabolite profiling of seedling exudate and seedling extract

Metabolomics was performed using a Dionex UltiMate 3000 UHPLC system coupled to a Bruker micrOTOF-Q mass spectrometer equipped with an ESI source (± ionization modes). Chromatographic separation was achieved on a ZORBAX Eclipse XDB-C18 column (1.8 µm, 100 x 3 mm) using a water/acetonitrile gradient (both with 0.05% formic acid) at 0.4 mL min⁻¹ over 30 minutes. Gradient conditions were as follows: 0.0−1.0 min 3% B; 1.0−14.0 min 3−20% B; 14.0−20.0 min 20−45% B, 20.0−24.5 min 45−100% B, 24.5−26.5 min 100% B, 26.5−26.55 min 100−3% B, and 26.55−30.0 min 3% B. The flow rate of the mobile phase was 400 µL min⁻¹ and injection volume was 20 μL. The column temperature was maintained at 40°C. UV chromatograms were acquired at 229, 260, 310, and 345 nm. MS settings included a 325°C drying gas (8 L min⁻¹), 2.5 bar nebulizer pressure, 15 eV collision energy, and a scan range of m/z 50–1200. The system was calibrated using sodium formate cluster as internal calibrant prior to each run, and all data were post-processed with Compass DataAnalysis software version 4.3.0 (Bruker, Bremen, Germany). Acquired LC-MS data were initially transformed into .mzML files with in-house script and pre-processed in MS-DIAL 5 (Takeda *et al*., 2024) for peak picking, deconvolution, peak alignment, peak identification, and gap filling separately in both negative and positive ionization modes. The detailed parameters are as follows: 1. Feature detection was conducted as follows: Smoothing method: Linear Weighted Moving Average; Smoothing level: 3; Minimum peak height: 1000; Minimum peak width: 5; Average peak width: 30; Mass slice width: 0.1; Retention time begin: 0 (min); Retention time end: 100 (min); MS1 mass range begin: 0; MS1 mass range end: 1200; MS2 mass range begin: 50; MS2 mass range end: 1200; MS1 tolerance for centroid: 0.01; MS2 tolerance for centroid: 0.025; Max charge number: 2; Max isotopes detected in ms1 spectrum: 2. Peak deconvolution was conducted as follows: Sigma window value: 0.7; Amplitude cut off: 0; Keep isotope range: 5; Exclude after precursor: True; Keep original precursor isotopes: False; Andromeda delta: 100; Andromeda max peaks: 12; Feature Alignment and gap filling parameters: Retention time tolerance for alignment: 0.3; Retention time factor for alignment: 0.5; Spectrum similarity tolerance for alignment: 0.8; spectrum similarity factor for alignment: 0.5; MS1 tolerance for alignment: 0.015; Force insert peaks in gap filling: True;

The pre-processed datasets were then introduced in MetaboAnalyst 5.0 (Pang *et al*., 2022) for postprocessing, including missing value imputation, data filtering, normalization to internal standards, data transformation (log10) and data scaling (Pareto). Afterwards, the datasets were visualized in sparse Partial Least Squares Discriminant Analysis (sPLS-DA) to assess the effect of different treatments compared to untreated control WT.

### Metabolite annotation and chemical ontology determination of seedling exudates and seedling extracts

Metabolites were annotated according to the Metabolomics Standards Initiative (Sumner *et al*., 2007). Level 1 identifications were confirmed by matching the retention time and MS/MS spectrum with those of authentic standards analyzed with the same LC-MS method. Level 2 (putative) annotations were obtained by matching MS2 spectra against in-house and public databases using MS-DIAL 5 (80% score cutoff, 0.01 Da MS1 tolerance) (Takeda *et al*., 2024). To maximize annotation coverage the generated peak table with the underlying MS_2_ spectra was submitted to the Global Natural Products Social Molecular Networking (GNPS) server for Feature Based Molecular Networking (Nothias *et al*., 2020) and spectral search against spectral databases. The annotation level of each metabolite and mirror plots of experimental and reference spectra are given in Supplementary Table 2.

For the determination of the chemical ontologies, the datasets corresponding to each individual seedling and exudate treatment were preprocessed separately. After preprocessing the obtained MS_2_ spectra were analyzed with CANOPUS (Dührkop *et al*., 2021) and a chemical ontology was assigned to each metabolic feature with high quality MS_2_ spectra based on the ClassyFire (Djoumbou Feunang *et al*., 2016) chemical ontology nomenclature. In total, five levels of chemical ontologies were calculated for each metabolic feature ranging from level 5 ontology, Subclass, Class, Superclass and Kingdom ontology as well as ontology based on the Natural Products Classifier (NPC) nomenclature (Kim *et al*., 2021).

For quantification, peak areas were normalized to seedling dry weight and internal standards (ampicillin/pOHB). Prior to statistical analysis missing values were imputed with one-fifth of the minimum detected value of each feature (1/5 limit of detection). Features detected between 0-1 minutes and between 26-30 minutes corresponding to the wash-out phase of chromatography were removed from the dataset. In addition, features presenting a Relative Standard deviation over 30% in the pooled QC samples were also removed. Statistical analysis was performed using one-way ANOVA with Benjamini-Hochberg correction with criteria of False Discovery Rate (FDR) ≤ 0.05. Post hoc comparisons between each treatment and untreated control were conducted by Tukey’s HSD test. Differences were considered significant if adjusted *P <* 0.05 and the absolute log_2_ fold change (|log_2_ FC|) ≥ 0.5 and then the results were visualized in volcano plots for each treatment. Statistically significant between each treatment and untreated control is indicated by asterisk: * adjusted *P* < 0.05, ** adjusted *P* <0.01, *** adjusted *P* < 0.001.

### GLS profiling of seedling exudate and seedling extract

Glucosinolates (GLSs) were extracted from freeze-dried exudates and around 2 mg of homogenized seedling tissue using 300 µL of 85% methanol containing 0.02 mM pOHB as an internal standard. After vortexing and centrifugation (2500 × g), 250 µL of the supernatant was loaded onto 96-well 0.45 µm filter plates pre-filled with DEAE Sephadex A-25 resin. The columns were washed sequentially with 70% methanol and water before overnight incubation with 20 µL of sulfatase for on-column desulfation. The following day, desulfated GLS were eluted with 100 µL of water into a 96-well collection plate using a Rotanta 460 centrifuge and filtered (0.22 µm) for LC-MS/QqQ analysis (Crocoll *et al*., 2016).

### Statistical analysis of GLS profile

To assess treatment effects on the levels of different types of exuded GLSs and GLSs in seedling, statistical analysis was used to test for the significant differences in GLS abundance across four treatments and untreated control in R (version 3.6.0). For relative quantification, the peak areas of GLS were normalized to the peak area of internal standard pOHB and dry weight of seedlings, and then multiply the response factors and amount of internal standard, as described in previous study (Crocoll *et al*., 2016). Prior to analysis, the Shapiro-Wilk test was used to assess normality of the dataset, and Levene’s test was performed to evaluate the homogeneity of variance of the dataset. Depending on whether these assumptions were met or violated, parametric or non-parametric test were used. Significance groupings were derived from adjusted p-value (adjusted *P* < 0.05) and converted into compact letter display using the multcompView package.

### Transcript profiling of seedling

Total RNA was extracted from 300–500 mg of frozen seedlings using the E.Z.N.A. Plant RNA kit and sequenced on an Illumina NovaSeq X Plus platform. Following quality filtering with fastp, transcripts were quantified via kallisto (v0.51.1) (Bray *et al*., 2016). Coding sequence (CDS) data for *Arabidopsis thaliana* were retrieved from Phytozome (Goodstein *et al*., 2012) and used to build the reference index. Pseudoalignment of pair-end reads was performed against the *A. thaliana* CDS reference. Consistency across biological replicates and treatments was validated using sPLS-DA and Pearson correlation coefficients of TPM values. Differential gene expression analysis was conducted using DESeq2 (Love *et al*., 2014) with significant defined as |log₂ fold change | ≥ 1 and the adjusted p-value was ≤ 0.05, as determined using the Benjamini-Hochberg correction for multiple testing. Functional enrichment was performed separately for up- and downregulated DEGs, utilizing clusterProfiler (Wu *et al*., 2021) for Gene Ontology (GO) and g:Profiler2 (Raudvere *et al*., 2019) for KEGG pathway analysis, with a significance threshold of *P* < 0.05 and adjusted *P* (Benjamini-Hochberg FDR) < 0.05.

### Construction of seedling metabolite-transporter-exudate network

To investigate the associated relationship between internal metabolite pools, transporter gene expression, and secreted metabolite pools (exudates) under phosphate starvation, nitrogen starvation, chitin and flg22 conditions, we employed a Structural Equation Modelling (SEM) (Stein *et al*., 2017; Igolkina & Samsonova, 2018) framework implemented in the R package lavaan (Rosseel, 2012). For each treatment, common differential response metabolites share in both seedling and seedling exudate, and transporter gene expression counts were extracted with treatment replicates (n = 3) and untreated controls (n = 3), yielding six observations per metabolite-transporter gene pair. All variables were log-transformed prior to analysis. For each combination of transporter gene and treatment-specific metabolite, a two-equation mediation model was fitted:

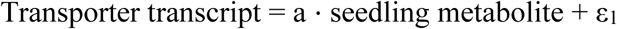

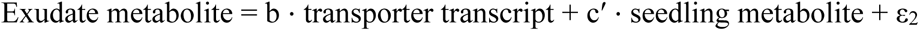

Where path a represents the effect of internal metabolite abundance on the transporter gene expression, path b represents transporter-mediated secretion (the effect of transporter gene on exudate output controlling for internal metabolites level), c′ is the residual direct effect of the internal pool on exudation independent of the transporter. All the path coefficients were estimated simultaneously by maximum likelihood. The indirect effect (transporter-mediation) was defined as the product of a ⋅ b with its standard error derived using the second-order Sobel delta method (Sobel, 1982). The statistical significance assessed via a two-tailed z-test. Transporter-metabolite pairs were retained for biological interpretation if the transporter-mediated path reached statistical significance (path b: BH-adjusted P < 0.05). Retained pairs were further classified into four biological strategies based on the pattern of path significance and coefficient directionality: (1) Mandatory Gatekeeper, defined by full mediation (path a and path b both significant, BH-adjusted P < 0.05; direct path c′ non-significant, P > 0.05), indicating the transporter constitutes the sole conduit between the internal and secreted pools; (2) Active exporter, defined by a positive b coefficient in transporter localized to the plasma membrane, indicating net outward flux; (3) Sequestration, defined by a negative b coefficient in the vacuole-localized genes, indicating reduction of metabolite in exudation; (4) Significant Mediator, consist of all other retained pairs exhibiting partial mediation. Because each mediation model contains three observed variables and three paths, it is saturated (zero degrees of freedom); global fit indices are therefore not informative, and inference was based on the significance of individual path coefficients after Benjamini–Hochberg correction. Given the small number of observations per model (n = 6), SEM results were used to prioritize candidate transporter–metabolite pairs rather than as evidence of causality. Subcellular localization data were retrieved from SUBA consensus database (Hooper *et al*., 2014).

### Module-Metabolite integrated correlation analysis

Weighted gene co-expression network analysis (WGCNA) (Langfelder & Horvath, 2008) was performed on gene expression matrix from different treatments and control, each with three biological replicates. Gene expression matrix was filtered (count per million (CPM) > 1 in ≥ 3 samples), normalized, and log_2_-transformed using edgeR (Robinson *et al*., 2010). The 8000 genes with the highest variance across all samples were used to construct networks, to focus on genes that respond to the treatments and to reduce noise from low-variance genes. Network were constructed with soft-thresholding power (R^2^ ≥ 0.7) (Langfelder & Horvath, 2008). Topological overlap matrices (TOM) were computed, and co-expression modules were identified using dynamic tree cutting (minimum module size = 30) and merged at a correlation threshold of 0.75. Module eigengenes were correlated with treatment traits using biweight midcorrelation with significance assessed by adjusted *P* (Benjamini–Hochberg FDR) < 0.05. Eigengene membership (kME) values were computed for hub gene ranking. To explore the association between gene co-expression patterns and metabolite accumulation in the seedling exudates and seedling respectively, module eigengenes (MEs) from WGCNA analysis were correlated with exuded metabolite abundances from log-transformed, z-scored exudate data using Spearman’s rank correlation. Significant associations were defined by Spearman’s rank correlation coefficient |rho| ≥ 0.4 and adjusted *P* (Benjamini–Hochberg FDR) ≤ 0.2. Correlation matrices and significant ME-metabolites pairs were visualized as clustered heatmap.

### Untargeted substrate screening in *Xenopus laevis* oocytes

UMAMIT29 transport activity was performed in *X. laevis* oocytes using Arabidopsis seedling extract as a complex substrate pool. The plant extract was prepared as described by (Theodorou *et al*., 2025). Oocytes were injected with 50.6 nL of UMAMIT29 cRNA or nuclease-free water (mock) and maintained for 72 h at 16 °C in pH 7.4 Kulori buffer containing 90 mM NaCl, 1 mM KCl, 1 mM MgCl2, 1 mM CaCl_2_ and 10 mM HEPES (pH 7.4), supplemented with 100 μg mL-1 amikacin. Import assays in oocytes were performed as described previously (Jørgensen *et al*., 2017) with some modifications. Dried plant extract was resuspended in pH 5.0 Kulori buffer, with 10 mM MES replacing HEPES, containing 5% (v/v) ethanol. After a 5-min preincubation in pH 5.0 Kulori buffer, oocytes were incubated in 500 μL of plant extract for 1 h at room temperature. The oocytes were then washed four times with pH 5.0 Kulori buffer. Oocytes were homogenized in 75 μL of 50% (v/v) methanol containing 2.5 μM each of p-hydroxybenzyl glucosinolate, caffeine, and lidocaine (5 oocytes per replicate, 4 biological replicates per group). Extracts were kept at -20 °C overnight, centrifuged for 20 min at 4 °C, diluted to 20% methanol, filtered through a 0.22-μm PVDF membrane and analysed by Q-TOF mass spectrometry in positive- and negative-ion modes.

## Data Availability

The raw RNA sequencing data and processed gene expression matrices generated in this study have been deposited in the Gene Expression Omnibus (GSE333601).

Metabolomics raw mass spectrometry data and processed peak tables have been deposited at the NIH Common Fund’s National Metabolomics Data Repository (NMDR) website, the Metabolomics Workbench, https://www.metabolomicsworkbench.org where it has been assigned Study ID ST004859.

R scripts used for the SEM network analysis, WGCNA and module-metabolite correlation analysis will be available at GitHub once the paper is published.

All other data supporting the findings of this study are available within the article and its supplementary information files.

## Funding

The work is supported by Villum Investigator award to Barbara Ann Halkier (No. 37798, the Villum Foundation), and by China Scholarship Council to F.N..

## Declaration of interests

The authors declare no competing interests.

## Author contributions

D.X., F.N.: Conceptualization, Data curation, Formal Analysis, Investigation, Methodology, Software, Validation, Visualization, Writing-original draft, Writing-review editing. C.T.: Data curation, Formal Analysis, Investigation, Methodology, Software, Writing-review editing. C.C. : Data curation, Methodology. J.L.: Methodology. Data curation, Formal Analysis. M. M.: Investigation, Methodology.

## Acknowledgments

We thank B.A. Halkier and E.S.T Aller for their valuable comments on the manuscript; the support staff at Department of Plant and Environmental Sciences, University of Copenhagen for technical assistance.

## Declaration of generative AI and AI-assisted technologies in the manuscript preparation process

During the preparation of this manuscript, the authors used Microsoft Copilot to assist with language editing. All text was subsequently reviewed and revised by the authors, who take full responsibility for the content of the published article.

## Supplemental information (SI)

## Supplemental figures

**Fig. S1.**
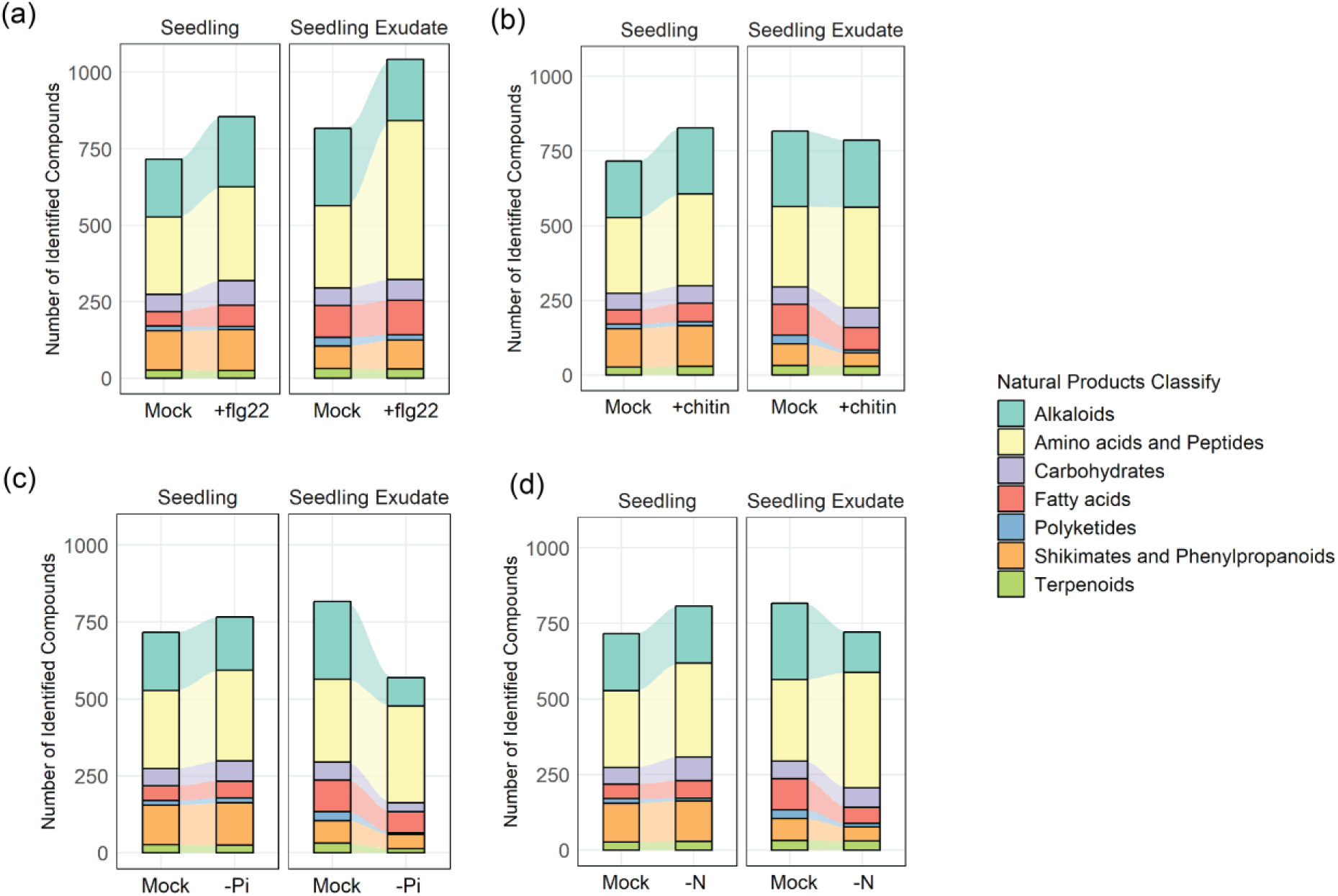
(a)-(d) Comparison of number of metabolic features with determined ontologies between untreated control and different treatments of seedling and seedling exudate, categorized by Natural Products Classifier (NPClassifier) at pathway level (Alkaloids, Amino acids and Peptides, Carbohydrates, Fatty acids, Polyketides, Shikimates and Phenylpropanoids, and Terpenoids) in both ionization modes.

**Fig. S2.**
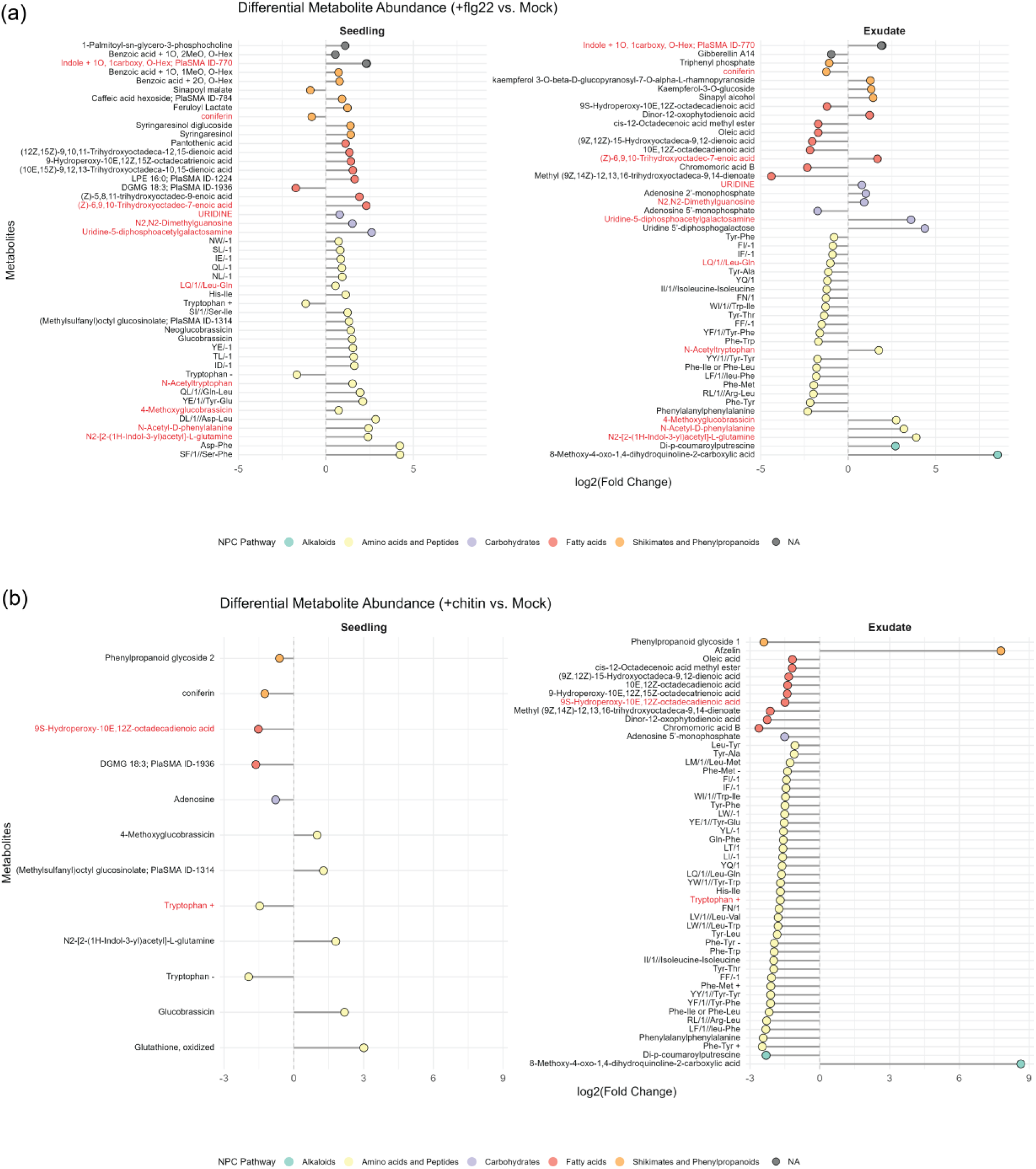
Differential abundance of metabolites between seedling and seedling exudate under (a) flg22 treatment and (b) chitin treatment. Results were only shown the significantly annotated metabolites compared to mock with cut-off of adjusted P < 0.05 and the absolute mean log2 fold change (|log2 FC|) value ≥ 0.5. And each annotated metabolite was assigned to a pathway based on NPC ontology. Shared stress-responding metabolites by both seedling and exudate are highlighted in red. The duplicated dots are the isomers from the same compound. Phenylpropanoid glycoside 1 represents 4-((2S,3S)-3-(Hydroxymethyl)-5-((1E)-3-hydroxyprop-1-en-1-yl)-7-methoxy-2,3-dihydro-1-benzofuran-2-yl)-2-methoxyphenyl hexopyranoside. And Phenylpropanoid glycoside 2 represents 4-((3R,4S)-4-Hydroxy 4-(4-hydroxy-3-methoxybenzyl)-3-(hydroxymethyl)tetrahydrofuran-2-yl)-2-methoxyphenyl β-D-glucopyranoside

**Fig. S3.**
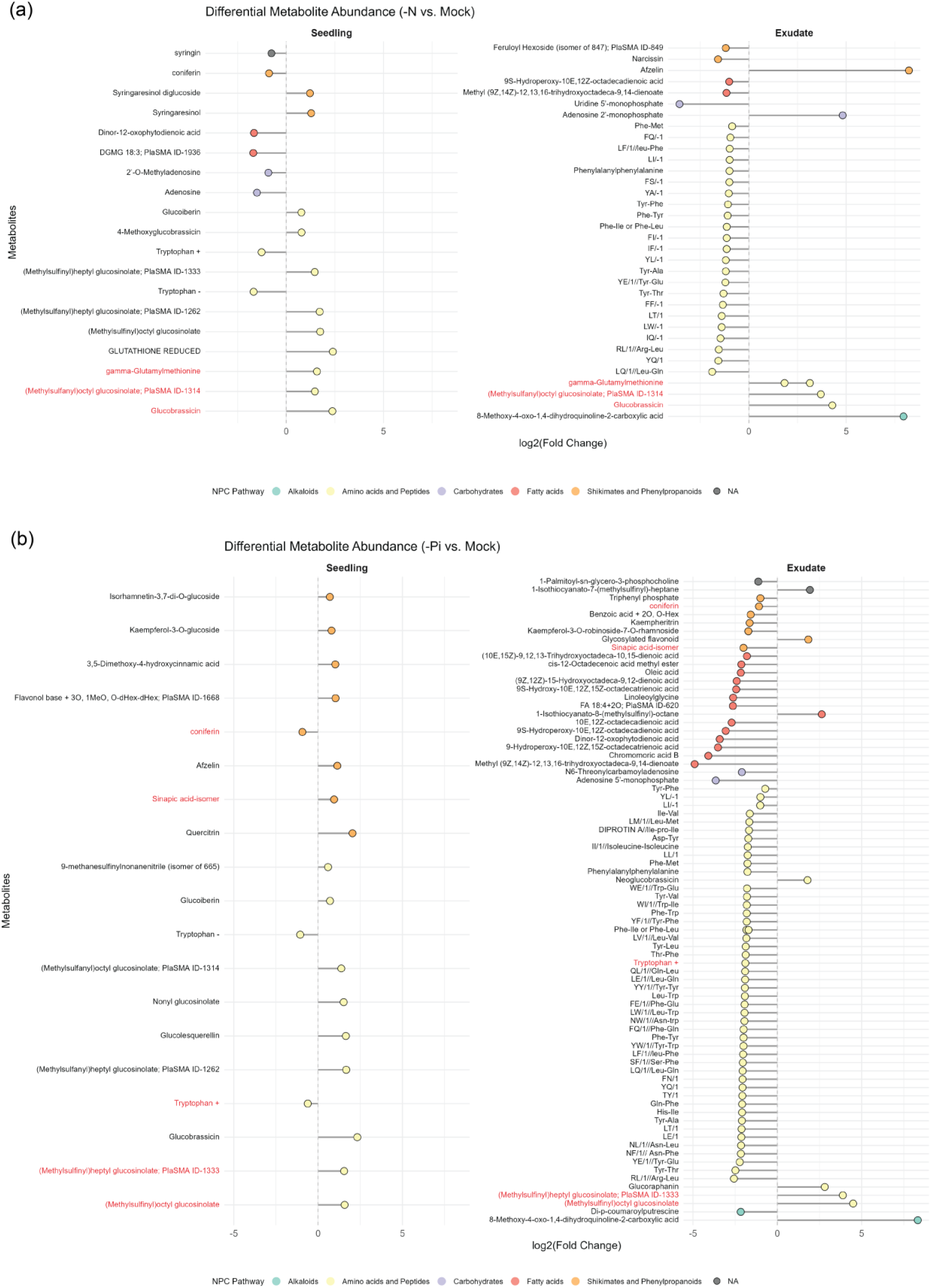
Differential abundance of metabolites between seedling and seedling exudate under (a) nitrogen starvation and (b) phosphate starvation. Results were only shown the significantly annotated metabolites compared to mock with cut-off of adjusted P < 0.05 and the absolute mean log2 fold change (|log2 FC|) value ≥ 0.5. And each annotated metabolite was assigned to a pathway based on NPC ontology. Shared stress-responding metabolites by both seedling and exudate are highlighted in red. The duplicated dots are the isomers from the same compound. Glycosylated flavonoid represents 5,7-dihydroxy-2-(4-hydroxy-3-methoxyphenyl)-3-[3,4,5-trihydroxy-6-[[(2R,3R,4R,5R,6S)-3,4,5-trihydroxy-6-methyloxan-2-yl]oxymethyl]oxan-2-yl]oxychromen-4-one.

**Fig. S4.**
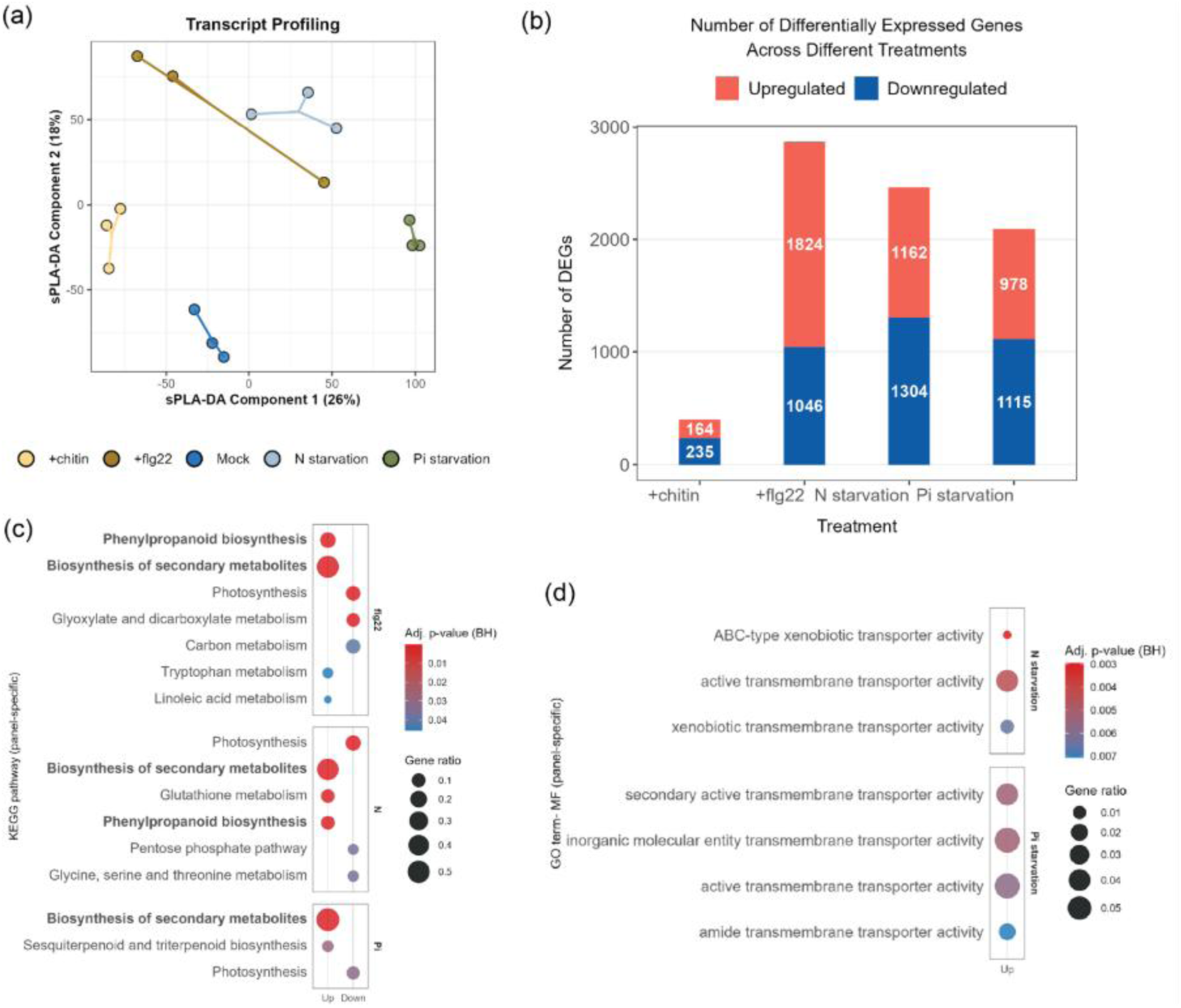
Distinct transcripts and differential response patterns in seedling (a) sPLS-DA scores plots of TPM (transcript per million) in seedling after 48-hour treatment with flg22, chitin, nitrogen and phosphate starvations. Three biological replicates per treatment. Colors represent different treatments including untreated Arabidopsis Col-0 (hereafter referred to as untreated control). (b) Number of differentially expressed gene across different treatments, with (|log₂ fold change |) ≥ 0.5 and the adjusted P < 0.05. (c) KEGG pathway enrichment analysis of DEGs with (|log₂ fold change |) ≥ 1 and the adjusted P < 0.05 under flg22, nitrogen starvation, and phosphate starvation. (d) Transporter-specific biological process (BP) from Gene Ontology (GO) analysis of DEGs with (|log₂ fold change |) ≥ 1 and the adjusted P < 0.05.

**Fig. S5.**
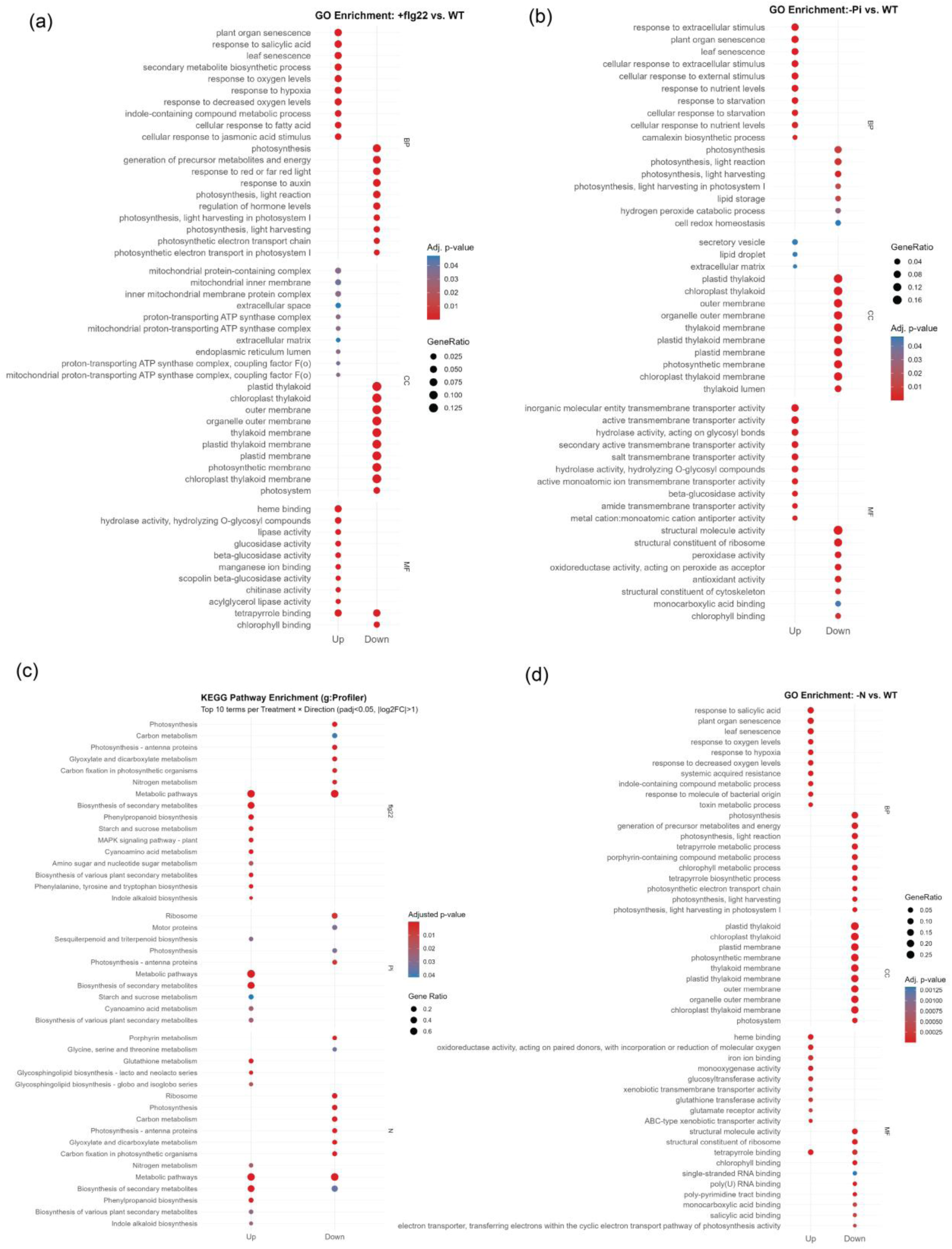
Gene Ontology (GO) analysis separately for each DEG set (Up and Down) and each ontology: Biological Process (BP), Molecular Function (MF), and Component (CC) and (c) KEGG pathway enrichment analysis of DEGs with (|log₂ fold change |) ≥ 1 and the adjusted P < 0.05 under (a) flg22, (b) phosphate starvation, and (d) nitrogen starvation.

**Fig. S6.**
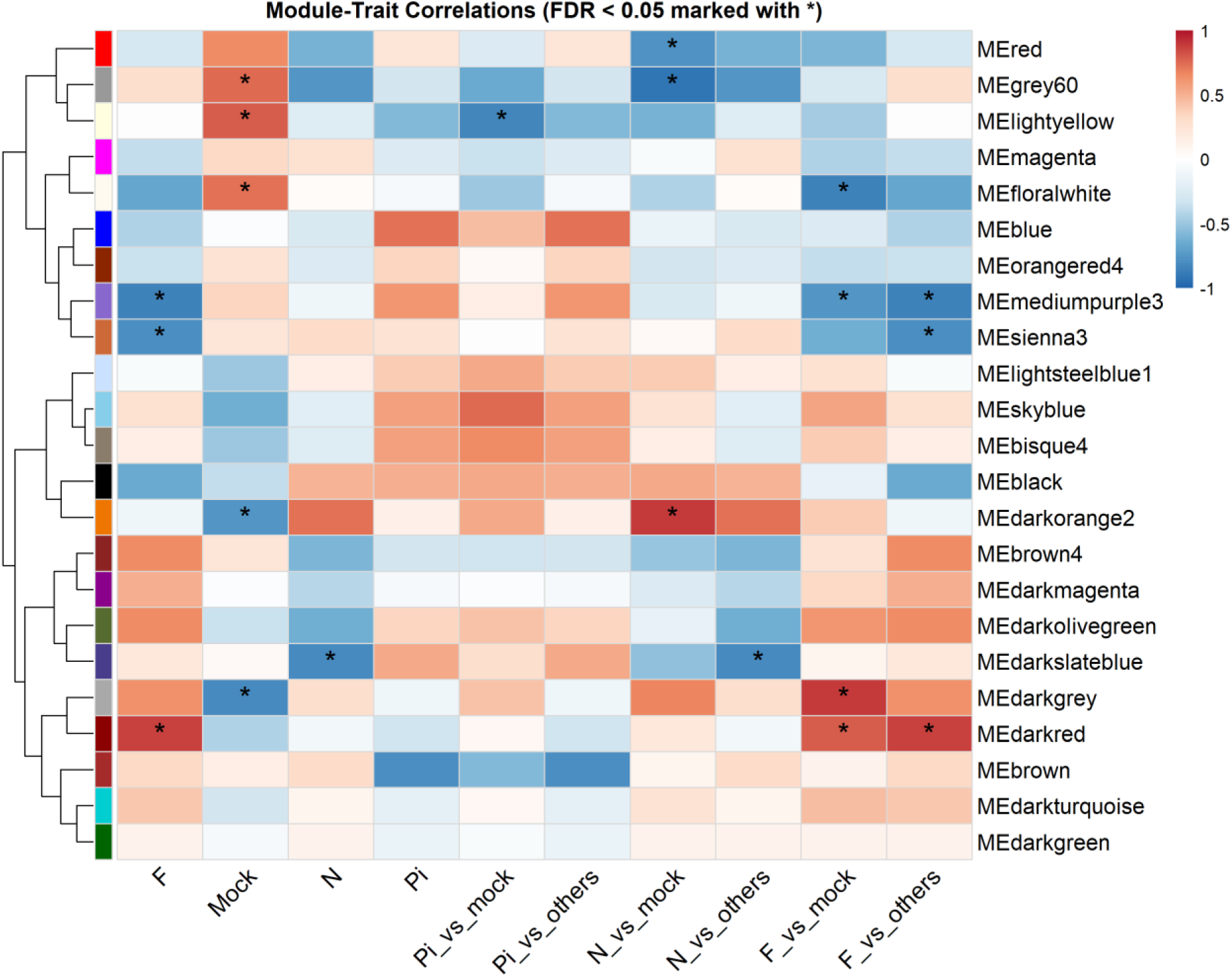
Heatmap of correlation between module eigengenes and treatments and untreated control. Red color represents positively high correlation, and blue color represents negative correlation. Module eigengenes were correlated with treatment traits using biweight midcorrelation with significance assessed by adjusted P (Benjamini-Hochberg FDR) < 0.05. Modules including darkgrey and darkred show positive associations with the flg22 (F) condition; darkorange2 and blue show positive association with both −N and −Pi. Several control-associated modules (e.g., grey60, lightyellow, and floralwhite) show high association with untreated mock.

**Fig. S7.**
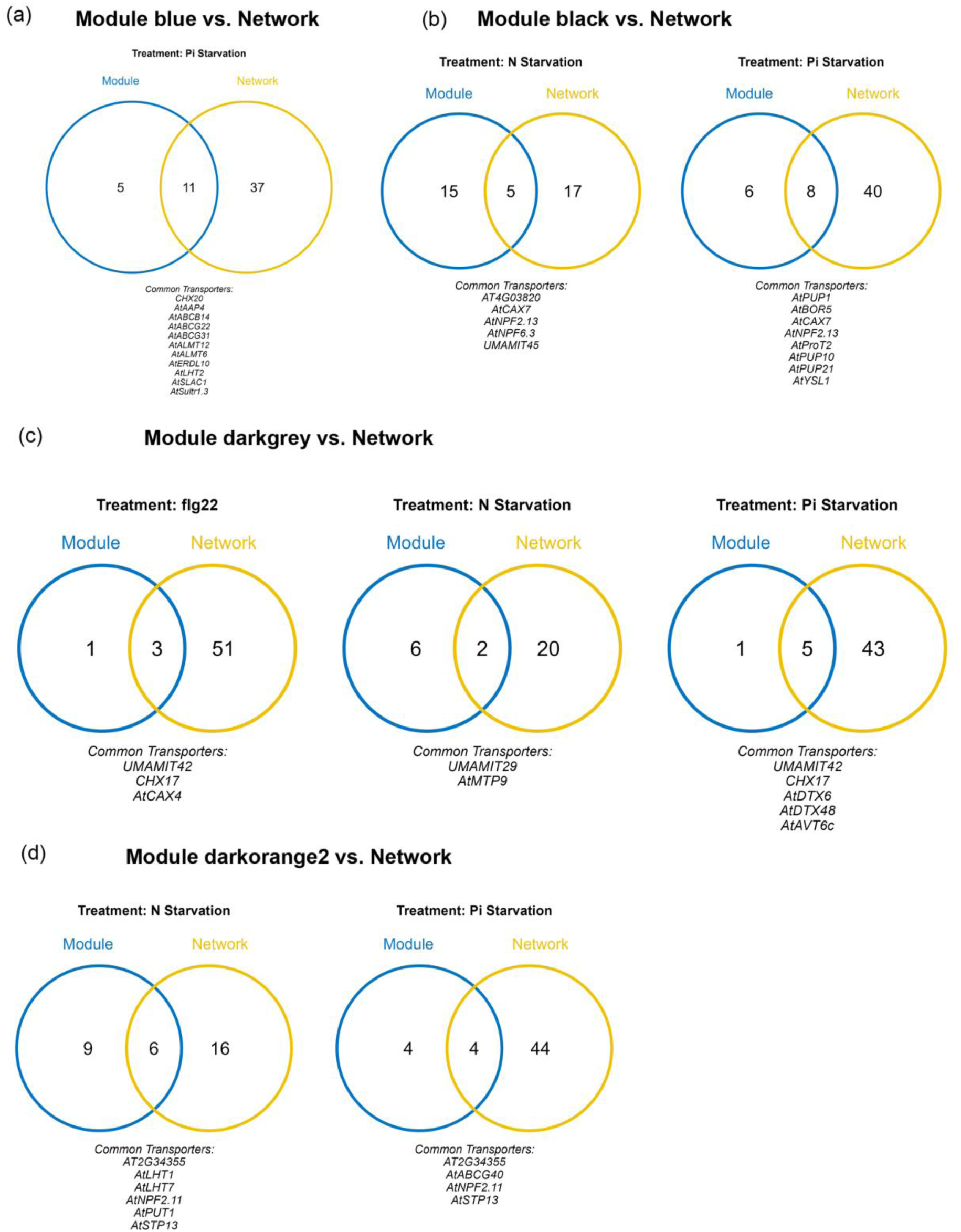
(a) - (d) Venn diagrams illustrating the common transporters shared in both seedling metabolite-transporter-exudate network analysis and module-metabolite integrated correlation analysis with Benjamini-Hochberg correction across all the tests within each treatment (adjusted P < 0.05).

**Fig. S8.**
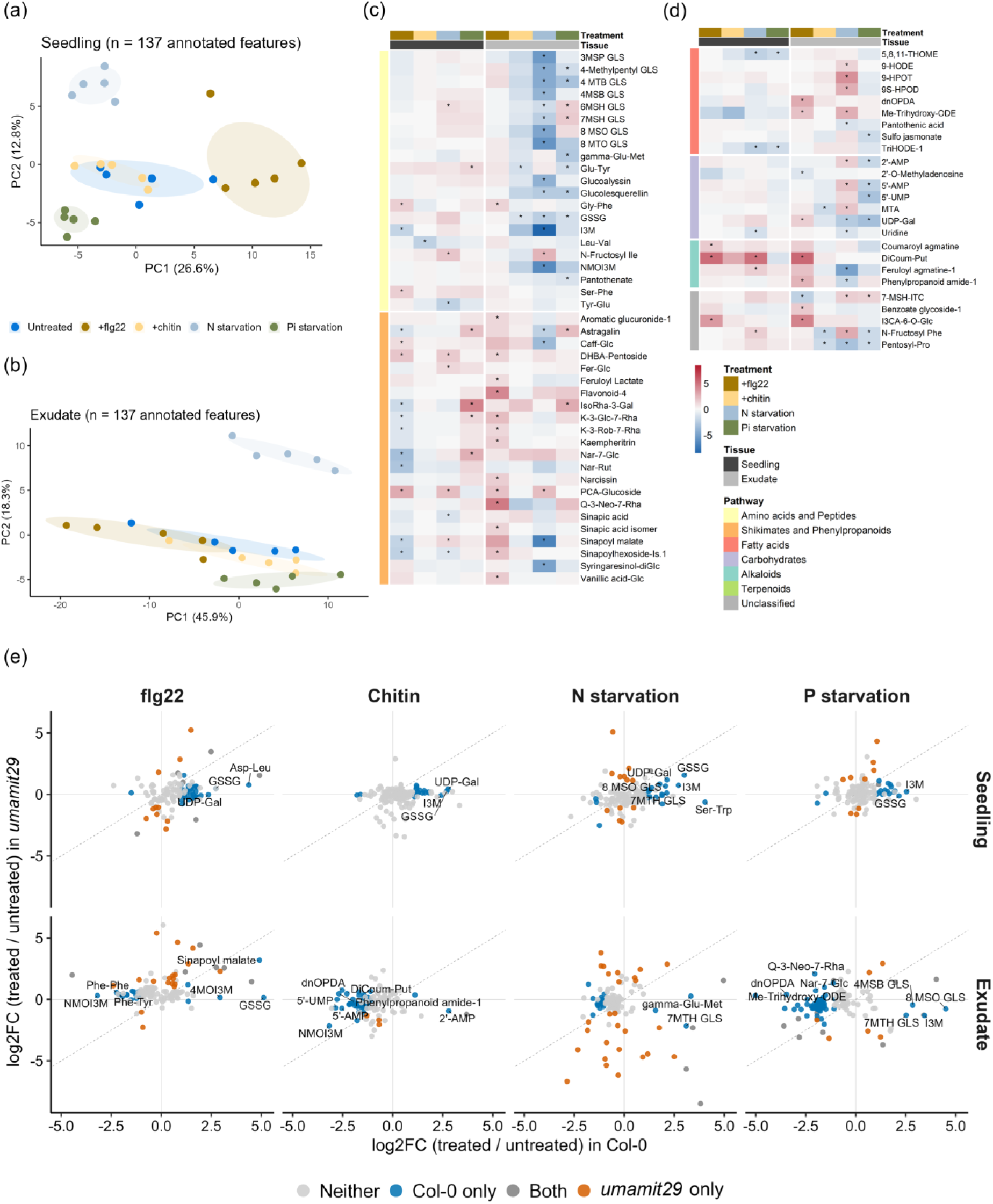
(a) Principal component analysis (PCA) plots of 2-week-old *umamit29* seedlings after 48-hour treatment with flg22, chitin, nitrogen and phosphate starvation and (b) 4-hour of exudation with 159 annotated metabolites. (c)-(d) Heatmaps showing the mean value of log2FC for differential response metabolites shared in both *umamit29* seedling and seedling exudate and grouped by NPC ontology. Statistically significant between each treatment and untreated control is indicated by asterisk: * adjusted P < 0.05, ** adjusted P <0.01, *** adjusted P < 0.001. (e) Log2 fold change (treated/untreated) of each metabolite annotated in both genotypes (n=128), computed within Col-0 (x axis) and umamit29 (y axis), for seedling (top) and seedling exudate (bottom) under flg22, chitin, nitrogen starvation, and phosphate starvation. Colors indicate significance (FDR < 0.05, |log2fold change | > 1) on Col-0 only (blue), *umamit29* only (orange), both (dark grey) or neither (light grey); the dash line marks identical responses. Label: Col-0-specific responders with |log2fold change | > 2. 5 biological replicates per treatment.

**Fig. S9.**
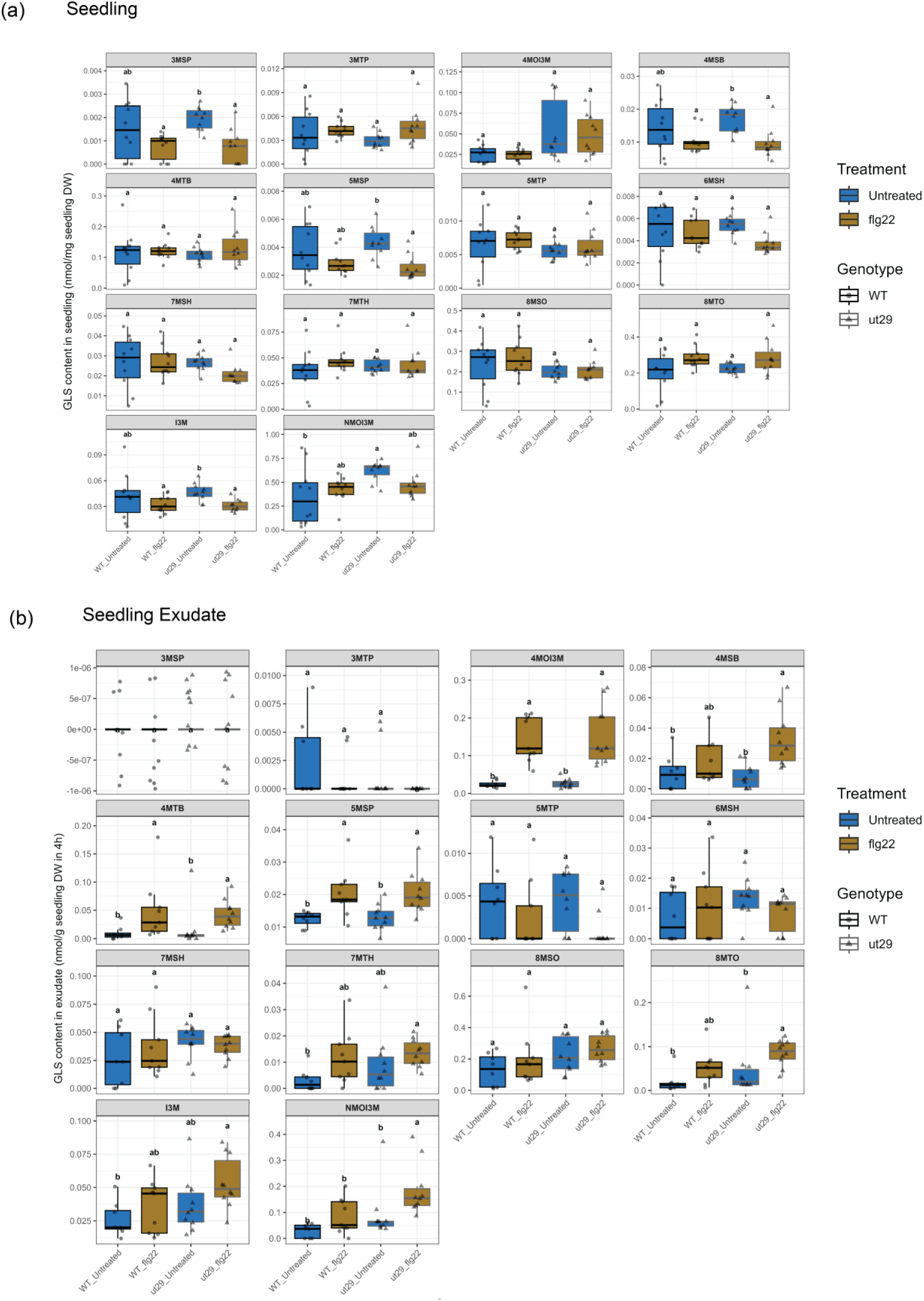
Experiment 1. GLS content in (a) seedling and (b) seedling exudates under flg22 treatment of both WT and umamit29 single mutant. Normality and variance homogeneity were verified via Shapiro-Wilk and Levene’s tests, respectively. Statistical analyses (parametric or non-parametric) were selected based on whether these assumptions were met Different letters indicate statistically significant differences (P < 0.05). 3MSP (3-methylsulfinylpropyl); 3MTP (3-methylthiopropyl); 4MSB (4-methylsulfinylbutyl); 4MTB (4-methylthiobutyl); 5MSP (5-methylsulfinylpentyl); 5MTP (5-methylthiopentyl); 6MSH (6-methylsulfinylhexyl);7MSH (7-methylsulfinylheptyl); 7MTH (7-methylthioheptyl); 8MSO (8-methylsulfinyloctyl); 8MTO (8-methylthiooctyl); I3M (indol-3-ylmethyl); NMOI3M (N-methoxyindol-3-ylmethyl); 4MOI3M (4-methoxyindol-3-ylmethyl) glucosinolate.

**Fig. S10.**
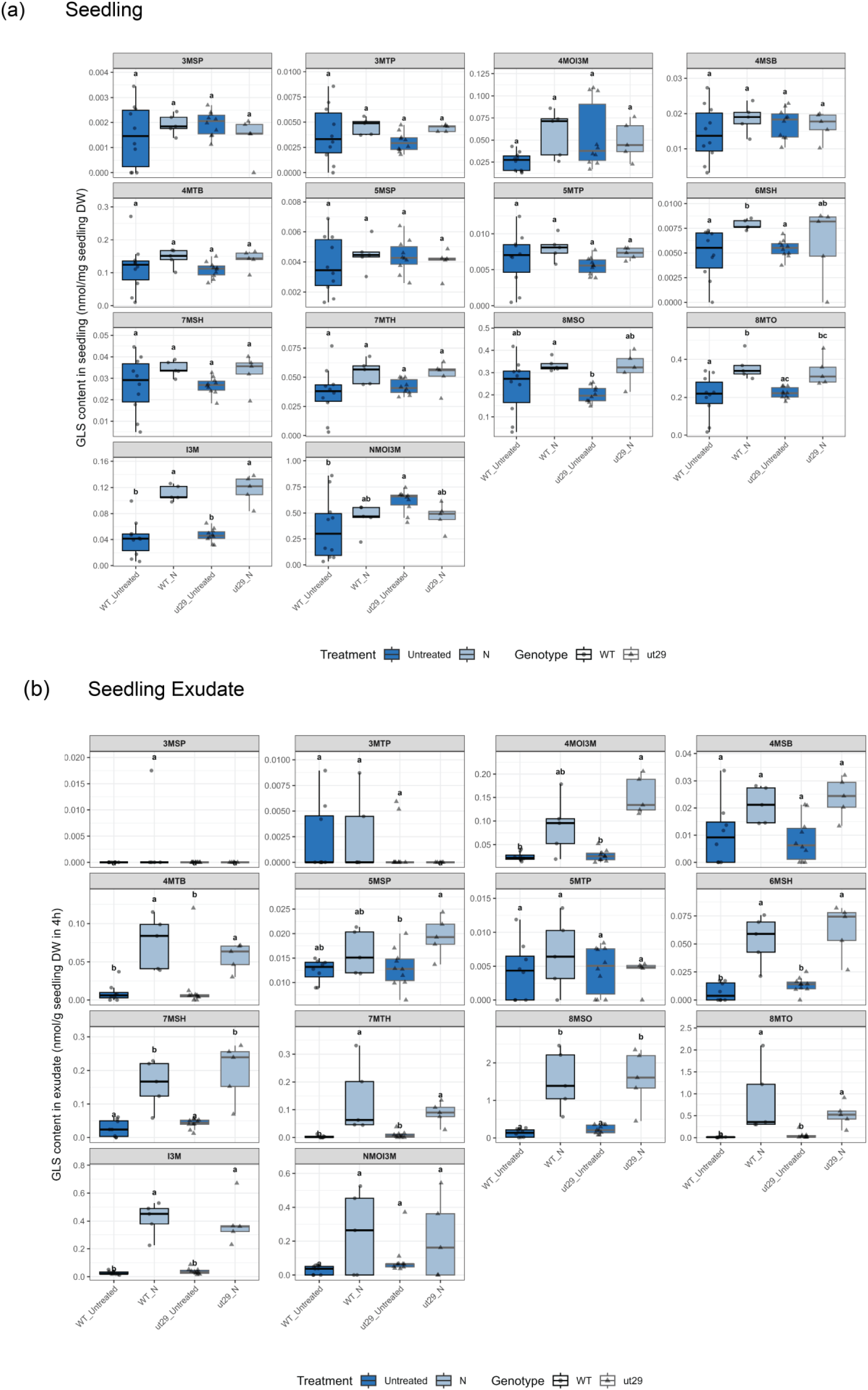
Experiment 1. GLS content in (a) seedling and (b) seedling exudates under nitrogen starvation of both WT and umamit29 single mutant. Normality and variance homogeneity were verified via Shapiro-Wilk and Levene’s tests, respectively. Statistical analyses (parametric or non-parametric) were selected based on whether these assumptions were met Different letters indicate statistically significant differences (P < 0.05). 3MSP (3-methylsulfinylpropyl); 3MTP (3-methylthiopropyl); 4MSB (4-methylsulfinylbutyl); 4MTB (4-methylthiobutyl); 5MSP (5-methylsulfinylpentyl); 5MTP (5-methylthiopentyl); 6MSH (6-methylsulfinylhexyl);7MSH (7-methylsulfinylheptyl); 7MTH (7-methylthioheptyl); 8MSO (8-methylsulfinyloctyl); 8MTO (8-methylthiooctyl); I3M (indol-3-ylmethyl); NMOI3M (N-methoxyindol-3-ylmethyl); 4MOI3M (4-methoxyindol-3-ylmethyl) glucosinolate.

**Fig. S11.**
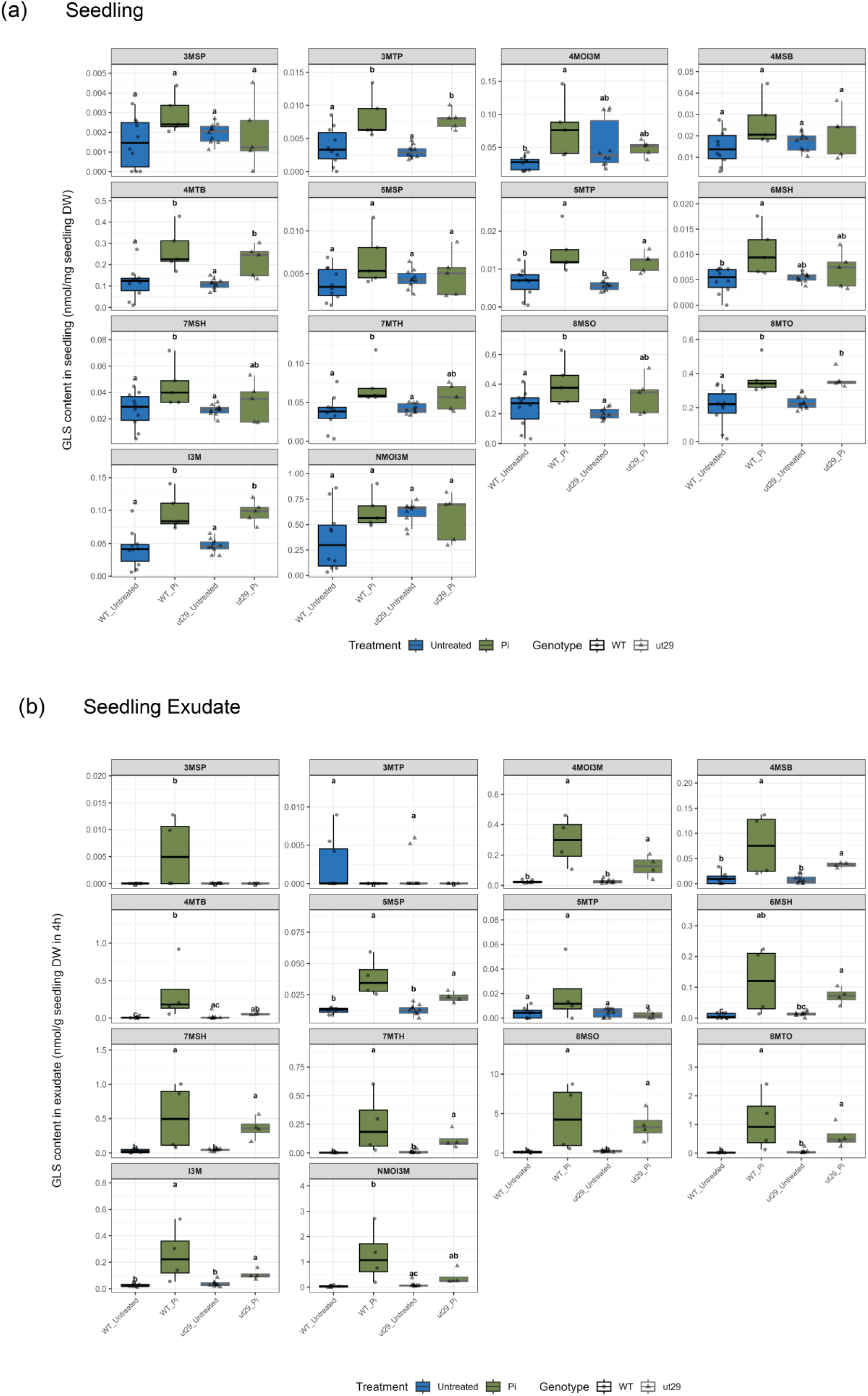
Experiment 1. GLS content in (a) seedling and (b) seedling exudates under phosphate starvation of both WT and umamit29 single mutant. Normality and variance homogeneity were verified via Shapiro-Wilk and Levene’s tests, respectively. Statistical analyses (parametric or non-parametric) were selected based on whether these assumptions were met Different letters indicate statistically significant differences (P < 0.05). 3MSP (3-methylsulfinylpropyl); 3MTP (3-methylthiopropyl); 4MSB (4-methylsulfinylbutyl); 4MTB (4-methylthiobutyl); 5MSP (5-methylsulfinylpentyl); 5MTP (5-methylthiopentyl); 6MSH (6-methylsulfinylhexyl);7MSH (7-methylsulfinylheptyl); 7MTH (7-methylthioheptyl); 8MSO (8-methylsulfinyloctyl); 8MTO (8-methylthiooctyl); I3M (indol-3-ylmethyl); NMOI3M (N-methoxyindol-3-ylmethyl); 4MOI3M (4-methoxyindol-3-ylmethyl) glucosinolate.

**Fig. S12.**
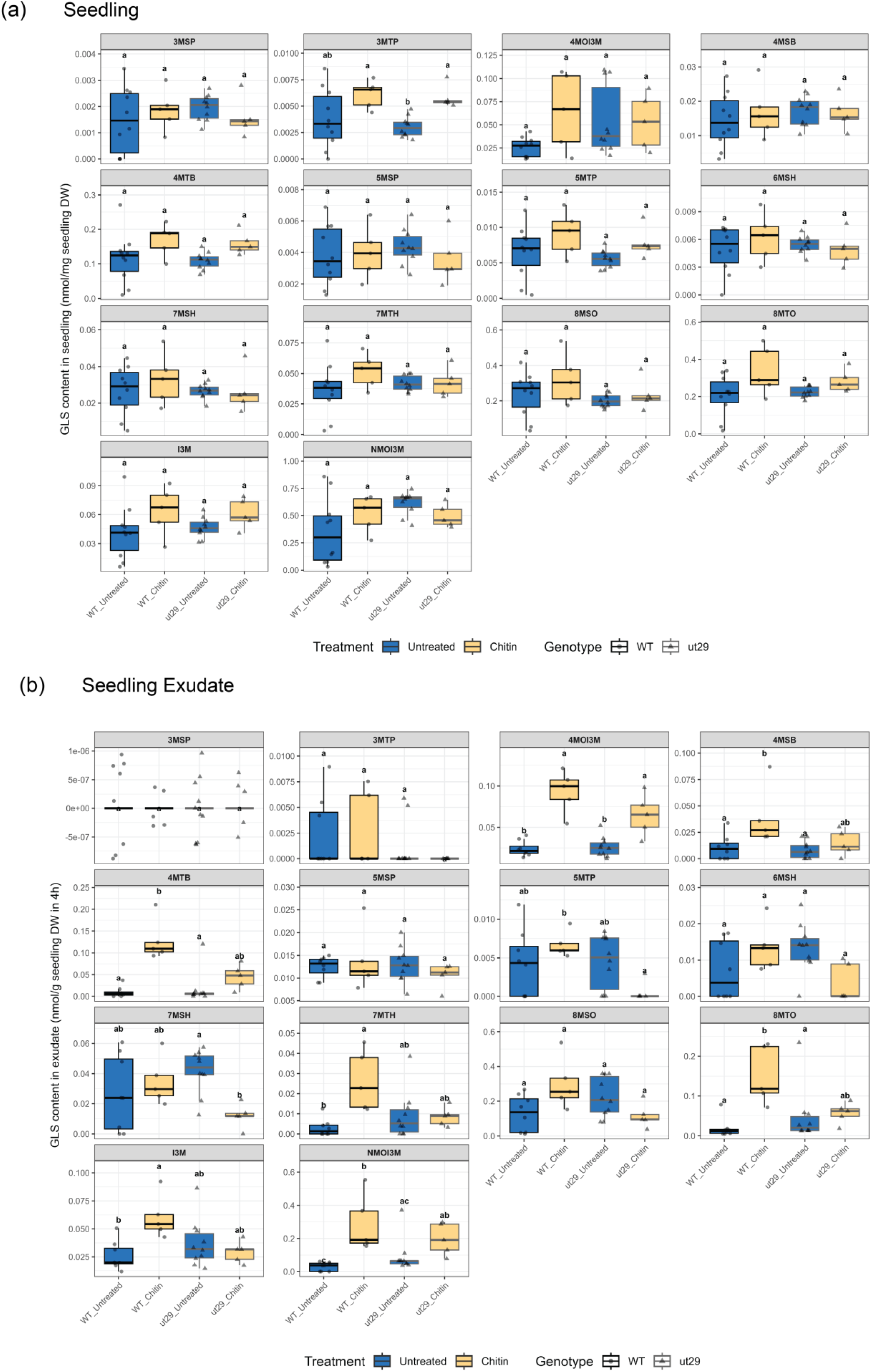
Experiment 1. GLS content in (a) seedling and (b) seedling exudates under chitin treatment of both WT and umamit29 single mutant. Normality and variance homogeneity were verified via Shapiro-Wilk and Levene’s tests, respectively. Statistical analyses (parametric or non-parametric) were selected based on whether these assumptions were met Different letters indicate statistically significant differences (*P* < 0.05). 3MSP (3-methylsulfinylpropyl); 3MTP (3-methylthiopropyl); 4MSB (4-methylsulfinylbutyl); 4MTB (4-methylthiobutyl); 5MSP (5-methylsulfinylpentyl); 5MTP (5-methylthiopentyl); 6MSH (6-methylsulfinylhexyl);7MSH (7-methylsulfinylheptyl); 7MTH (7-methylthioheptyl); 8MSO (8-methylsulfinyloctyl); 8MTO (8-methylthiooctyl); I3M (indol-3-ylmethyl); NMOI3M (N-methoxyindol-3-ylmethyl); 4MOI3M (4-methoxyindol-3-ylmethyl) glucosinolate.

## Supplementary tables

**Supplementary Table S1.** Chemical ontology table of untreated seedling and seedling exudate.

**Supplementary Table S2.** Annotated metabolites of seedling and seedling exudate.

**Supplementary Table S3.** Seedling metabolite-transporter-exudate metabolite network analysis.

**Supplementary Table S4.** Module eigengenes (ME)-seedling and ME-exudate metabolites integrated analysis.

**Supplementary Table S5.** KEGG and GO analysis of modules from ME-exudate analysis.

**Supplementary Table S6.** SEM analysis of transporter-enriched modules.

**Supplementary Table S7.** Known transporter-metabolite pairs in Table S6.

| **AGI code** | **Transporter** | **Metabolite** | **ChEBI ID** | **Module_treatment** | **Evidence level** | **Literature** |
|---|---|---|---|---|---|---|
| AT3G47960 | AtNPF2.10 | JA-Ile | CHEBI:137043 | Blue_Pi | L1 | (Saito *et al.*, 2015) |
| AT3G47960 | AtNPF2.10 | 4 MTB GLS | CHEBI:79325 | Blue_Pi | L1 | (Nour-Eldin *et al.*, 2012) |
| AT3G47960 | AtNPF2.10 | 7 MSH GLS | CHEBI:132553 | Blue_Pi | L1 | (Xu *et al.*, 2017) |
| AT5G62680 | AtNPF2.11 | I3M | CHEBI:29028 | Darkorange2_N | L1 | (Nour-Eldin *et al.*, 2012) |
| AT5G62680 | AtNPF2.11 | 4 MTB GLS | CHEBI:79325 | Darkorange2_N | L1 | (Nour-Eldin *et al.*, 2012) |
| AT5G62680 | AtNPF2.11 | 7 MSH GLS | CHEBI:132553 | Darkorange2_N | L1 | (Xu *et al.*, 2017) |
| AT4G01430 | UMAMIT29 | I3M | CHEBI:29028 | Darkgrey_N | L1 | (Xu *et al.*, 2023) |
| AT4G01430 | UMAMIT29 | 4 MTB GLS | CHEBI:79325 | Darkgrey_Pi | L1 | (Xu *et al.*, 2023) |
| AT4G01430 | UMAMIT29 | 8 MTO GLS | CHEBI:80989 | Darkgrey_N | L2 | (Xu *et al.*, 2023) |
| AT4G01430 | UMAMIT29 | 7 MSH GLS | CHEBI:132553 | Darkgrey_N | L2 | (Xu *et al.*, 2023) |
| AT3G54140 | AtNPF8.1 | Tyr-Thr | CHEBI:141458 | Black_Pi | L2 | (Komarova *et al.*, 2008) |
| AT3G54140 | AtNPF8.1 | Leu-Trp | CHEBI:73590 | Black_Pi | L2 | (Komarova *et al.*, 2008) |
| AT5G46050 | AtNPF5.2 | Leu-Trp | CHEBI:73590 | Black_Pi | L2 | (Karim *et al.*, 2007) |
| AT5G46050 | AtNPF5.2 | Phe-Leu | CHEBI:91150 | Black_Pi | L2 | (Karim *et al.*, 2007) |
| AT1G30400 | AtABCC1 | GSH | CHEBI:16856 | Darkorange2_N | L3 | (Song *et al.*, 2010) |
| AT4G05120 | AtENT3 | MTA | CHEBI:17509 | Darkorange2_N | L3 | (Traub *et al.*, 2007) |
| AT3G13080 | AtABCC3 | GSH | CHEBI:16856 | Darkorange2_Pi | L3 | (Brunetti *et al.*, 2015) |
| AT5G55930 | AtOPT1 | lle-pro-lle | CHEBI:93213 | Black_Pi | L3 | (Lubkowitz, 2011) |
| AT2G26910 | AtABCG32 | 10,12-18:2 | CHEBI:44526 | Blue_Pi | L3 | (Bessire *et al.*, 2011) |
| AT1G17840 | AtABCG11 | 9-HOT | CHEBI:80447 | Blue_Pi | L3 | (Panikashvili *et al.*, 2007) |
| AT4G25640 | AtDTX35 | Afzelin | CHEBI:80790 | Black_N | L3 | (Thompson *et al.*, 2010) |
| AT1G28230 | AtPUP1 | MTA | CHEBI:17509 | Black_Pi | L3 | (Gillissen *et al.*, 2000; Bürkle *et al.*, 2003) |

**Evidence level L1**: Transport of this exact compound by this protein shown experimentally.
**Evidence level L2**: Protein has a demonstrated transport activity for the compound class (e.g. di/tripeptides, aliphatic glucosinolates); this specific compound not necessarily tested.
**Evidence level L3**: Plausible only by transporter family or related substrates.

## Notes

https://doi.org/http://dx.doi.org/10.21228/M8FV9Z

https://www.ncbi.nlm.nih.gov/geo/query/acc.cgi?acc=GSE333601

### Competing Interest Statement

The authors have declared no competing interest.

